# Machine learning-driven Tacrine molecule scaffold decoration for Alzheimer’s disease multitarget therapy

**DOI:** 10.64898/2026.12.21.775056

**Authors:** Adhithya M, Deeksha Kurthkoti Rajesh, Nayan M, Jaya Krishna Koneru, Mohsin Khan Pathan, Prakrity Singh, Lakshya Priyadarshi

**Author notes:** Correspondence: Prakrity Singh.

## Abstract

Alzheimer’s disease (AD) is a progressive neurodegenerative disorder that leads to a gradual decline in cognitive function and intellectual ability among older adults. Pathologically, AD is characterized by the accumulation of amyloid-*β* (A*β*) plaques and neurofibrillary tangles, which consist primarily of hyperphosphorylated tau protein that damages brain tissue. Because multiple biochemical pathways are involved in the progression of AD, transitioning from single-target therapeutics to multi-target-directed ligands represents a promising approach for addressing this multi-factorial disease. Here, we have designed and assessed the Tacrine derivatives for AD’s multi-target action computationally. The first FDA-approved drug for AD was Tacrine, but because of its severe hepatotoxicity, it is no longer used. Building on earlier reports that implicate C7 oxidation in the formation of reactive metabolites, this work employs a scaffold decoration approach to mask the C7 position while maintaining the core tetrahydroacridine pharmacophore, and examines how this modification affects predicted target binding and complex stability. Subsequently, the druggability and interactions of the newly generated compounds with three key targets of Alzheimer’s disease were evaluated: acetylcholinesterase (AChE), *β*-secretase 1 (BACE1) and glycogen synthase kinase-3*β* (GSK3*β*). Among all the decorated derivatives of Tacrine molecules, six were shortlisted across AChE, BACE1 and GSK3*β*, and three were examined in detail by molecular dynamics simulation (MD simulation) and binding free energy calculations. Fragment_33 showed the highest retention of docking-derived interactions during MD simulation studies, including the strong Phe294 (AChE) and Phe114 (BACE1) hydrogen bond interactions. Fragment_4 has shown the most favorable binding free energies throughout all three targets, although differences among the three fragments were comparable to the reported standard deviations. Fragment_4 and Fragment_64 also preserved key hydrophobic, hydrogen-bonding and *π*-stacking contacts with respect to their selected control molecules, and had higher predicted BBB permeability than Fragment_33. All prioritized candidates demonstrated favorable binding free energies across the investigated targets. These findings showcase that functionalizing the parent scaffold at the C7 position successfully obstructs the key bioactivation route linked to hepatotoxic metabolite formation while exhibiting multi-target therapeutic activity for AD.

**Graphical abstract:** 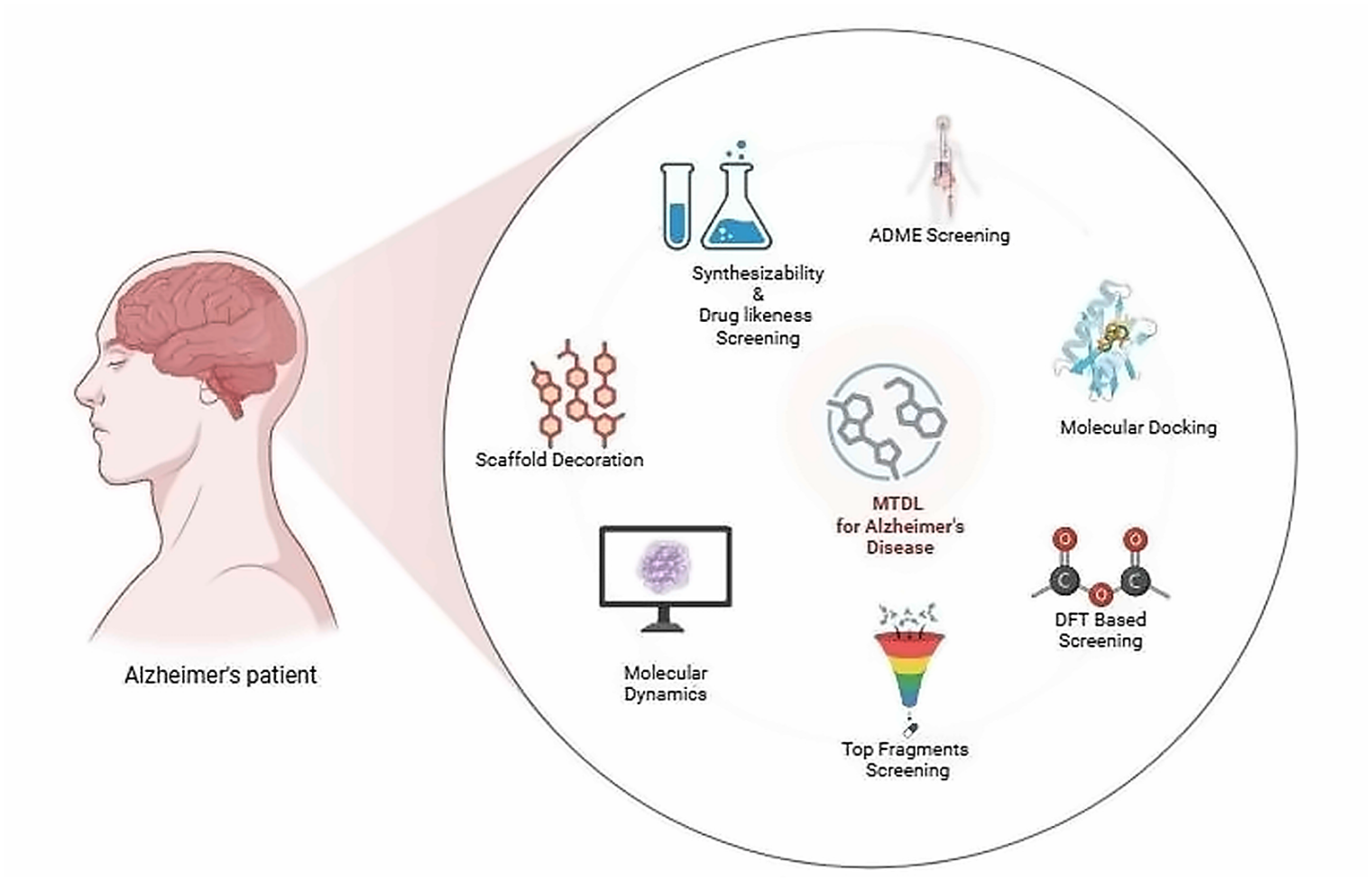

## 1 Introduction

One of the primary global health challenges associated with an aging population is Alzheimer’s disease (AD), which represents the most frequent form of dementia, accounting for 60 to 70% of cases worldwide (Duthey 2013). Although AD predominantly affects individuals over 65 years of age, early-onset forms (30–60 years) have also been documented due to genetic variations. As the global population ages, the prevalence of dementia continues to rise, making neurodegenerative disorders a central healthcare challenge of the twenty-first century (Nichols et al. 2019). Pathologically, accumulation of amyloid-*β* (A*β*) plaques and neurofibrillary tangles composed primarily of hyperphosphorylated tau protein leads to neuronal death, neuroinflammation, and tissue atrophy (Zhang et al. 2024). Memory and other cognitive domains progressively decline as a consequence of these pathological changes, accompanied by synaptic dysfunction, neuronal loss, oxidative damage, and progressive brain atrophy (Querfurth and LaFerla 2010).

AD pathogenesis has been linked to various mechanisms, such as cholinergic system dysfunction, A*β* accumulation, tau pathology, neuroinflammation, oxidative stress, biometal dyshomeostasis, glutamate excitotoxicity, microbiota-gut-brain axis dysregulation, and abnormal autophagy (Zhang et al. 2024). The convergence of these mechanisms demonstrates the extremely linked nature of Alzheimer’s disease pathogenesis and poses a significant barrier to conventional single-target therapy research.

Due to the multifactorial nature of AD, multitarget-directed ligands (MTDLs) which employ a single chemical entity to modulate multiple disease-relevant targets or pathways have gained significant interest (Cavalli et al. 2008). Unlike conventional single-target strategies, MTDLs have the capacity to simultaneously interfere with several interconnected pathological cascades, potentially providing broader pharmacological coverage for complex disorders such as AD (Ramsay et al. 2018). This strategy is particularly advantageous when pathogenic processes form complex networks where modulating one pathway directly influences another. Among the numerous molecular targets implicated in AD, acetylcholinesterase (AChE), beta-secretase 1 (BACE1), and glycogen synthase kinase-3 beta (GSK3*β*) represent three mechanistically distinct targets associated with core aspects of AD pathology (Sharma et al. 2025). To regulate cholinergic neurotransmission, AChE hydrolyzes acetylcholine (ACh) into choline and acetate. Because the cholinergic system plays a critical role in learning, attention, and memory, cholinergic deficits in AD correlate directly with cognitive impairment (Grabowska et al. 2025). BACE1 is a key enzyme responsible for initiating the amyloidogenic processing of amyloid precursor protein (APP) (Coimbra et al. 2024) by catalyzing the primary cleavage step that generates A*β* peptides, whose subsequent aggregation leads to plaque formation and neuronal toxicity (Coimbra et al. 2024). GSK3*β* serves as an additional link between neuronal signaling and tau pathology. As a constitutively active serine/threonine kinase, GSK3*β* plays a crucial role in neural function. Dysregulated GSK3*β* activity has been implicated not only in tau hyperphosphorylation and neurofibrillary tangle formation, but also in A*β* metabolism, synaptic plasticity, neurogenesis, memory, and inflammatory signaling (Lauretti et al. 2020). Consequently, AChE, BACE1, and GSK3*β* represent complementary molecular targets tied to cholinergic dysfunction, amyloidogenic processing, and tau pathology, respectively. Importantly, these pathways exhibit significant functional crosstalk. Evidence indicates that A*β* pathology can impair cholinergic neurotransmission through muscarinic and nicotinic acetylcholine receptor signaling pathways (Fronza et al. 2023). Alterations in nicotinic receptor signaling can affect the PI3K/AKT pathway, which regulates GSK3*β* activity; disruption of this signaling axis increases GSK3*β* activity, thereby promoting tau hyperphosphorylation (Ly et al. 2012; Llorens-Martín et al. 2014). Furthermore, GSK3*β*-mediated pathways and inflammatory transcription factors influence BACE1 expression levels (Jiang et al. 2020). These interdependent connections provide a clear biological rationale for developing therapeutic agents capable of simultaneously engaging all three targets.

Clinically established AChE inhibitors serve as valuable starting chemotypes for drug design, given that their predicted target binding and biological activity are well established (Čolović et al. 2013). Rivastigmine is a semi-synthetic derivative of physostigmine, a natural alkaloid isolated from Physostigma venenosum (Obi et al. 2023), whereas Donepezil is a fully synthetic piperidine derivative designed as a reversible and selective AChE inhibitor (Asiri and Mostafa 2010). These agents highlight the structural diversity of cholinesterase-directed scaffolds and illustrate how both natural products and synthetic libraries contribute to cholinesterase inhibitor development.

Tacrine (THA), the first acetylcholinesterase inhibitor approved for AD, was subsequently withdrawn from the market due to clinical hepatotoxicity (Wang et al. 2025). Studies indicated that this toxicity stems from Cytochrome P450 (CYP)-mediated metabolic bioactivation of the molecule into a highly reactive quinone intermediate (Bubley et al. 2023; Sorour et al. 2024; McEneny-King et al. 2017). Despite this safety limitation, the core scaffold retains significant binding capability across multiple AD-relevant targets beyond AChE, including BACE1 (Rizzo et al. 2011; Wu et al. 2017; Di Pietro et al. 2017) and GSK3*β* (Yao et al. 2021; Wu et al. 2024; He and Tam 2024), highlighting its potential as a candidate scaffold for multi-target-directed ligand design (Wu et al. 2017). This study was therefore conducted with a dual objective: masking the Tacrine scaffold at the C7 position – the site reported to be responsible for its metabolic bioactivation – as a first step towards mitigating toxicity risk, while systematically evaluating whether these structural modifications preserve predicted target binding and complex stability across AChE, BACE1, and GSK3*β*, thereby identifying candidates for further optimization and experimental testing (Fereidoonnezhad, Zali, et al. 2018; Fereidoonnezhad, Mostoufi, et al. 2018).

## 2 Materials and Methods

### 2.1 Generation of Tacrine Derivatives

Scaffold decoration was carried out using the scaffold decoration module from QpiAI Pharma Platform built around a LibInvent generative model (Fialková et al. 2022) trained on over 60,000 molecules. Attachment points on the scaffold were automatically identified in the module using RDKit and SMARTS-based rules. Based on literature reports describing Tacrine hepatotoxicity and proposed modifications to prevent reactive metabolite formation (Morais et al. 2025), the C7 carbon was selected for functionalization (Figure 1). Fragment libraries were sampled at this position to generate decorated derivatives alongside their drug-likeness parameters and structural (SDF) files, yielding a total of 68 successfully generated molecules. (The structures of all the generated molecules are available in the Supplementary Material: Supplementary Figure 1)

**Figure 1:**
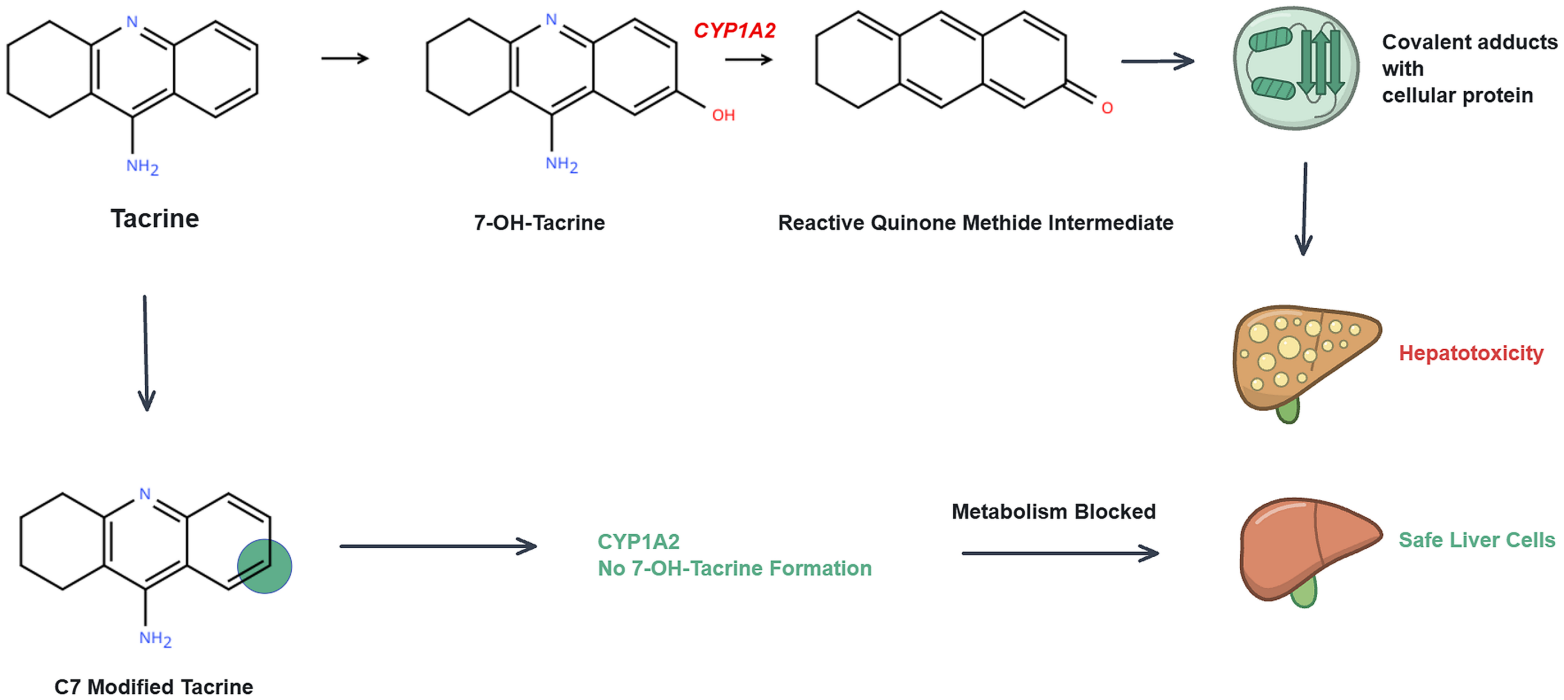
The Tacrine C7 position modification strategy and the 7-OH metabolite formation by CYP1A2 causing Hepatotoxicity pathway representation.

### 2.2 Drug-likeness and ADMET Evaluation of Scaffold-Decorated Molecules

All generated molecules were evaluated using Lipinski’s Rule of Five (Ro5), quantitative estimate of drug-likeness (QED), and synthetic accessibility (SA) scores computed via the RDKit (Landrum et al. 2015) integration in the QpiAI Pharma platform to assess druggability and synthetic feasibility. Subsequently, all candidate molecules were subjected to ADMET property predictions along with DILI prediction using a machine-learning-based method, ADMET-AI (v2), integrated within the platform (Swanson et al. 2024). Blood-brain barrier (BBB) permeability was predicted by the platform using the Martins classifier integrated within ADMET-AI (Martins et al. 2012).

### 2.3 Protein and Ligand Preparation and Molecular Docking

The end-to-end fully automated docking study was executed in the QpiAI Pharma platform. Protein target structures for AChE (4EY7), BACE1 (4JPE), and GSK3*β* (5HLN) (Cheung et al. 2012; Hunt et al. 2013; Wagner et al. 2016) were retrieved from the RCSB PDB following structure quality evaluation and prepared by platform docking pipeline which uses PDBFixer (v1.12.0) for handling non-standard residues, chain selection, and removing heterogens and water. The hydrogens and titration states were assigned at pH 7.4 using PDB2PQR (v3.6.1) (Dolinsky et al. 2007) with PROPKA (v3.5.1) pKa predictions (Søndergaard et al. 2011; Olsson et al. 2011), and incomplete side chains were rebuilt. Protein targets were converted to rigid PDBQT files with Open Babel (v3.1.1) (O’Boyle et al. 2011) using Gasteiger-Marsili partial charges. Ligands were parsed with RDKit (v2025.09.5), protonated at pH 7.4 with Dimorphite-DL (v2.0.2), embedded in 3D with ETKDGv3, MMFF-optimized, and converted to PDBQT with Open Babel (Gasteiger charges). Batch multi-protein and multi-ligand molecular docking was performed in QpiAI Pharma’s automated docking pipeline using AutoDock Vina (Version 1.2.7) (Eberhardt et al. 2021; Santos-Martins et al. 2025; Trott and Olson 2010) with grid box parameters centered on co-crystallized ligand positions: AChE grid dimensions (x = 25.3, y = 17.3, z = 22.4 Å) centered at (x = *−*14.108, y = *−*43.833, z = 27.670); BACE1 grid dimensions (x = 20.0, y = 20.4, z = 17.0 Å) centered at (x = 24.936, y = 15.173, z = 8.996); and GSK3*β* grid dimensions (x = 23.2, y = 18.1, z = 20.5 Å) centered at (x = 72.172, y = *−*4.444, z = 4.884). Docking runs utilized an exhaustiveness setting of 32 and a random seed of 42, generating up to 20 poses per run. Top-ranked binding poses were analyzed for key intermolecular interactions using PLIP (Schake et al. 2025).

Rank-sum consensus scoring of docking scores and PLIP interactions identified the top six decorated molecules with favorable target profiles over Tacrine and controls (Palacio-Rodríguez et al. 2019).

### 2.4 Quantum Chemical Calculations

DFT calculations were performed to evaluate the chemical reactivity and stability of the decorated molecules, assisting candidate prioritization for subsequent MD simulations. Electronic descriptors, including HOMO and LUMO energy levels, HOMO–LUMO energy gaps, ionization potential, electron affinity, electronegativity, chemical hardness, softness, and electrophilicity index, were computed using the PySCF engine (Sun et al. 2026) (using exchange-correlation functionals from libxc (Lehtola et al. 2018)) integrated in the QpiAI Pharma Platform (Parr et al. 1999; Parr and Yang 1984; Bharadwaj et al. 2021; Geerlings et al. 2003). Geometries were optimized using the B3LYP/6-311G(d,p) level of theory with water as solvent (Becke 1993; Lee et al. 1988; Stephens et al. 1994), followed by Koopmans’ theorem-based assessments to evaluate reactivity profiles and structural stability relative to the parent scaffold.

### 2.5 Molecular Dynamics and MM-PBSA Evaluation

All-atom MD simulations were carried out within the automated MD simulation pipeline along with MM-PBSA calculations within the QpiAI Pharma platform where the current study utilizes GROMACS (v2026.2) (Abraham et al. 2015) with the AMBER99SB-ILDN force field (Hornak et al. 2006) for proteins and GAFF2 (Wang et al. 2004) parameters for ligand topologies. Systems were solvated in a cubic box of TIP3P (Mark and Nilsson 2001) water molecules with a minimum periodic edge distance of 1.0 nm and neutralized with 0.15 M NaCl. In total, 24 MD simulations were conducted across six docking/DFT-selected candidates, Tacrine, and target control complexes. Energy minimization using the steepest descent algorithm (maximum force < 1000 kJ/mol/nm) was followed by NVT (2 ns, 310.15 K) and NPT equilibration (4 ns, 310.15 K, 1 bar) using the C-Rescale (Bernetti and Bussi 2020) and V-rescale (Bussi et al. 2007) algorithms. Production MD simulations were run for 100 ns using a 2 fs timestep and a leap-frog integrator (Hockney 1970). Long-range electrostatics were calculated using Particle Mesh Ewald (PME) (Darden et al. 1993; Essmann et al. 1995; Toukmaji et al. 2000; Sagui et al. 2004) with a 1.2 nm cutoff, van der Waals interactions were treated using force-switching (1.0–1.2 nm), and hydrogen bonds were constrained using the LINCS algorithm (Hess et al. 1997).

The structural stability parameters (RMSD, RMSF) were analyzed within the platform using standard GROMACS tools. The binding free energies were computed via MM-PBSA using g_mmpbsa (Kumari et al. 2014; Kollman et al. 2000) over 1000 snapshots extracted from the final 10 ns trajectory window at 10 ps intervals.

## 3 Results and Discussion

### 3.1 Targeting the C7 carbon of Tacrine for novel molecule generation

Tacrine was earlier approved by the FDA (1993) as the first drug for Alzheimer’s disease (AD), the drug was designed aiming the inhibition of cholinesterase (Crismon 1994), but it was withdrawn in the USA in 2013 because of its reported hepatotoxicity. But the binding nature and optimized physico-chemical properties of Tacrine made it a strong starting point for novel molecule generation strategies for multitarget-directed ligands (MTDLs) including scaffold decoration that address the multi-target directed biology of AD. Multiple studies have reported that the metabolism at the C7 position of Tacrine forms a reactive quinone methide intermediate, which is a key contributor to the hepatotoxicity shown by the molecules. We therefore decorated Tacrine at C7 with the aim of retaining its CNS-active scaffold, engaging two other highly studied AD targets, BACE1 and GSK3*β*, alongside AChE, and occupying the C7 site implicated in bioactivation.

The scaffold-decoration pipeline of QpiAI Pharma generated 68 novel C7-decorated derivatives, each with QED, synthetic accessibility (SA) score and Tanimoto similarity to Tacrine to describe drug-likeness, synthesizability and structural diversity.

### 3.2 C7 decoration improves predicted binding at all three targets

All 68 derivatives, Tacrine and the target-specific reference drugs were docked against AChE (PDB 4EY7), BACE1 (4JPE) and GSK3*β* (5HLN). Candidates were then ranked by docking score and binding-mode interactions (Supplementary Tables 1 and 2).

All the scaffold-decorated molecules (68) upon docking with all selected targets had shown promising docking scores and the derivatives outscored Tacrine at AChE and GSK3*β*, and 67 of the 68 did so at BACE1 (Figure 2A). To find molecules that perform consistently across targets in terms of binding score, we ranked the derivatives on each target and summed the three ranks; a mean-score ranking returned the same six fragments: Fragments_4, 64, 32, 33, 65 and 6 (Figure 2B).

**Figure 2:**
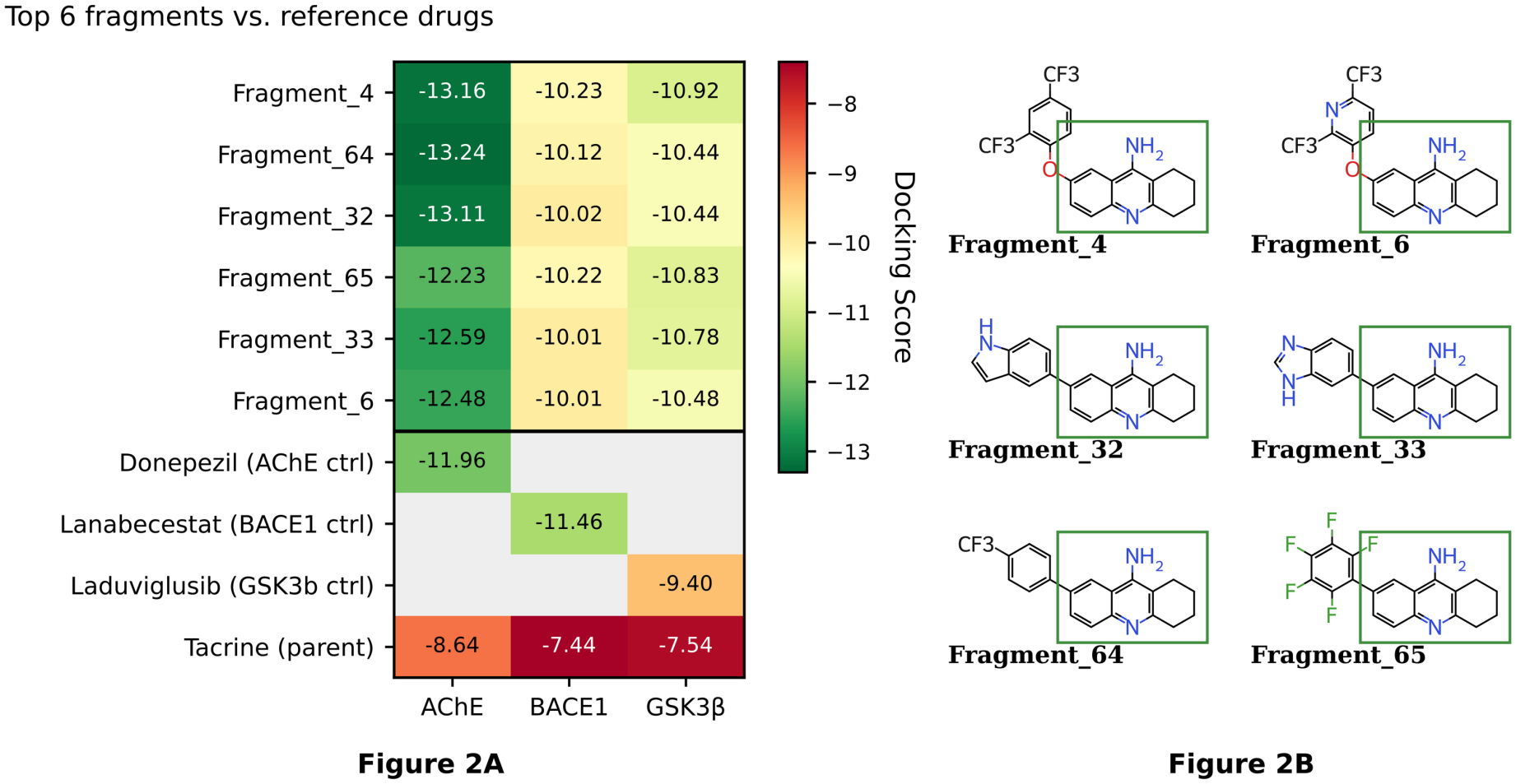
Panel A is a heatmap depicting the docking scores of top candidate molecules in comparison with parent Tacrine as well as the controls of individual targets. Fragment_4 ranked first overall (*−*13.165, *−*10.234 and *−*10.920 kcal/mol at AChE, BACE1 and GSK3*β*, respectively) and holds the best BACE1 score of all 68 derivatives, while Fragment_64 gave the best AChE score of the six leads (*−*13.237 kcal/mol). All six leads scored better than Tacrine at every selected target. Panel B shows the chemical structures of selected scaffold-decorated derivatives relative to parent Tacrine (marked in green outline) on the right.

These six fragments were carried forward to the interaction analysis against the reference drugs we have selected for all three targets.

### 3.3 The derivatives recover binding modes of the reference drugs

We next compared the docked poses of the six leads with those of Tacrine and the reference drugs, which here serve as interaction templates and the major standard for studying the binding shown by the derivatives. Residue numbers follow the docking structures; relative to standard literature numbering the offsets are *−*1 for AChE, +6 for BACE1 and +4 for GSK3*β*.

#### 3.3.1 Binding of selected Tacrine derivatives with AChE in comparison with Tacrine

Ligand binding in AChE observed at two subsites: the catalytic active site (CAS) at the base of the gorge, where Trp86 is the main *π*–*π* anchor and Tyr337, His447, Ser203, Glu202 and Gly448 add contacts, and the peripheral anionic site (PAS) at the gorge mouth, an aromatic cluster of Trp286, Phe295, Phe338, Tyr72, Tyr124 and Tyr341 (Mishra and Basu 2013; Peitzika and Pontiki 2023; Ahmad et al. 2024; Yang et al. 2025). Tacrine binds the CAS only, whereas Donepezil spans both subsites, anchoring its indanone ring at Trp86 and extending its benzylpiperidine group to Trp286, Tyr72, Tyr124 and Tyr341 (Kryger et al. 1999). Redocked Donepezil formed six reference interactions (Trp85, Trp285, Tyr336, Phe337, Tyr340 and Phe294).

Tacrine formed the fewest of these major contacts, so every decorated lead overlapped Donepezil’s interaction set more than the parent could replicate. Fragment_33 was the only derivative that reproduced all six contacts (Figure 3), suggesting that its C7 substituent restores a Donepezil-like dual-site binding geometry. Fragment_32, Fragment_4, Fragment_64 and Fragment_6 each retained five from the above-mentioned contacts, missing only the Phe294 hydrogen bond. Fragment_65 did not engage Trp285 at the PAS, which suggests that its electron-deficient pentafluorophenyl ring does not support the required stacking. Fragment_4, Fragment_64 and Fragment_6 also formed halogen bonds (to Ser292/Arg295, Arg295/Tyr340 and Asp73/Ser292/Arg295, respectively) that neither Tacrine nor Donepezil formed with the target; Fragment_6 notably shown a three-point halogen-bond network at the expense of conventional hydrogen bonding and adopted a mechanistically distinct orientation than the control.

**Figure 3:**
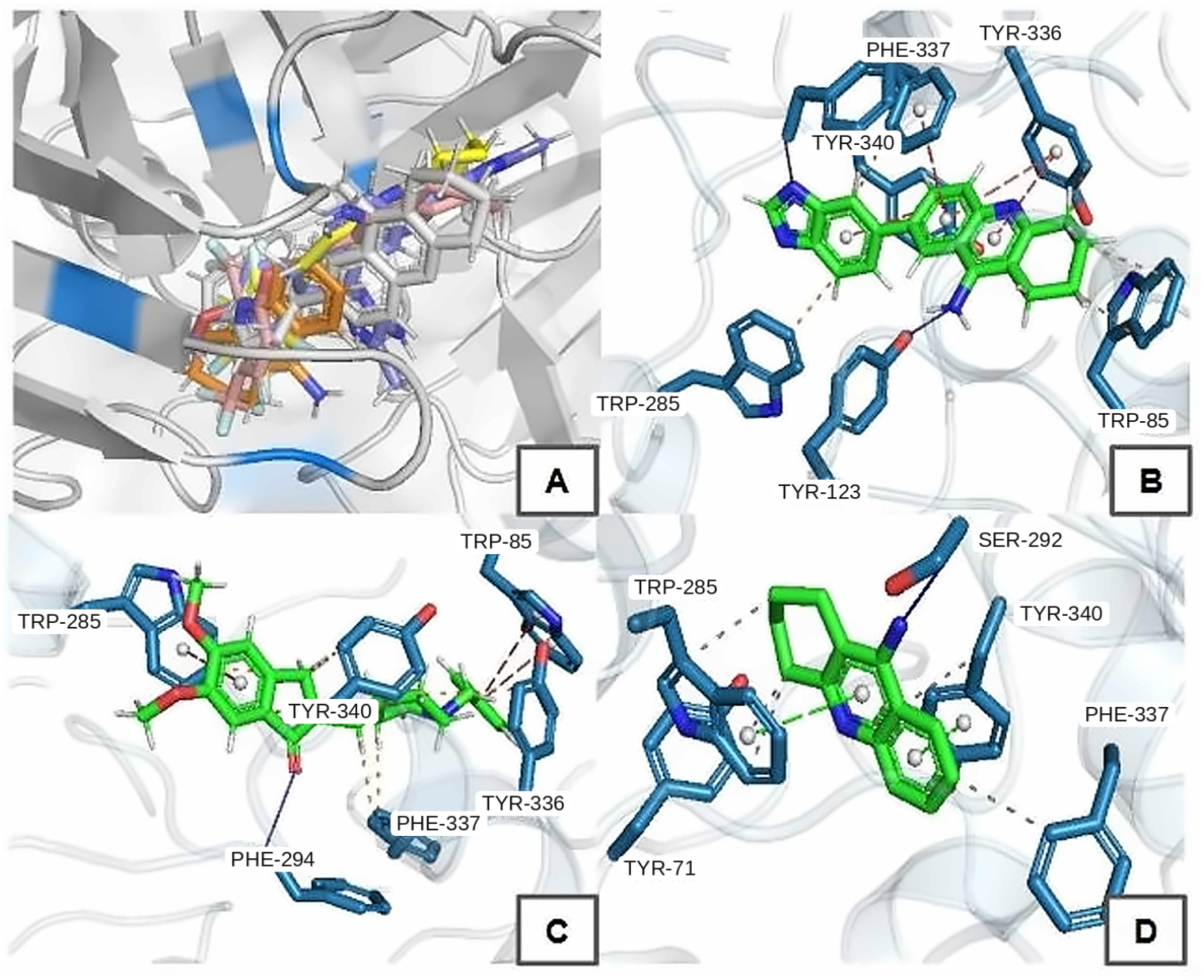
Interaction diagrams of Donepezil, Tacrine, and Fragment_33 within the AChE binding site. Fragment_33 reproduces all six core CAS/PAS contacts observed for Donepezil. (A) Overlay of Tacrine (magenta), Donepezil (green), and Fragment_33 (cyan) with active site residues shown in blue. Panels (B), (C), and (D) depict individual interaction networks for Fragment_33, Donepezil, and Tacrine, respectively (blue/green lines represent hydrogen bonds, orange lines indicate hydrophobic contacts, and red lines represent *π*-cation/*π*-*π* interactions).

#### 3.3.2 Binding of selected Tacrine derivatives with BACE1 in comparison with Tacrine

The BACE1 active site lies in a cleft between the N- and C-terminal lobes, centered on the catalytic dyad Asp32 and Asp228. A flexible *β*-hairpin flap (residues *∼*67–75) closes over the ligand through a conserved water bridge (Trp76–Tyr71–water–Ser35–Asp32), and hydrophobic S1 and S3 subpockets lined by Phe108 and Ile118 accept hydrophobic substituents. Lanabecestat engages Tyr77, Phe114, Ile124, Trp82 and Asp38 in docking numbering (Tyr71, Phe108, Ile118, Trp76 and Asp32 in mature-protein numbering; Xu et al. 2012; Liu et al. 2012).

Against the control molecule, Fragment_65 was the only derivative among all the selected molecules that engage the catalytic Asp38 directly through a hydrogen bond (Figure 4) where parent Tacrine itself fails to replicate the interaction. Fragment_4 also engaged Asp38 and the adjacent Asn43, through halogen bonding. The other four derivatives (Fragment_32, Fragment_33, Fragment_64 and Fragment_6) retained four of the five reference contacts, as Tacrine does, and Fragment_33 showed the broadest coverage, with dual contacts at Phe114 (hydrogen bond and hydrophobic) and Trp82 (hydrogen bond and *π*-stacking). Interaction gains at BACE1 were therefore more modest than at AChE. For BACE1, C7 decoration preserved Tacrine’s contacts and, for two derivatives, added engagement of the catalytic Asp38.

**Figure 4:**
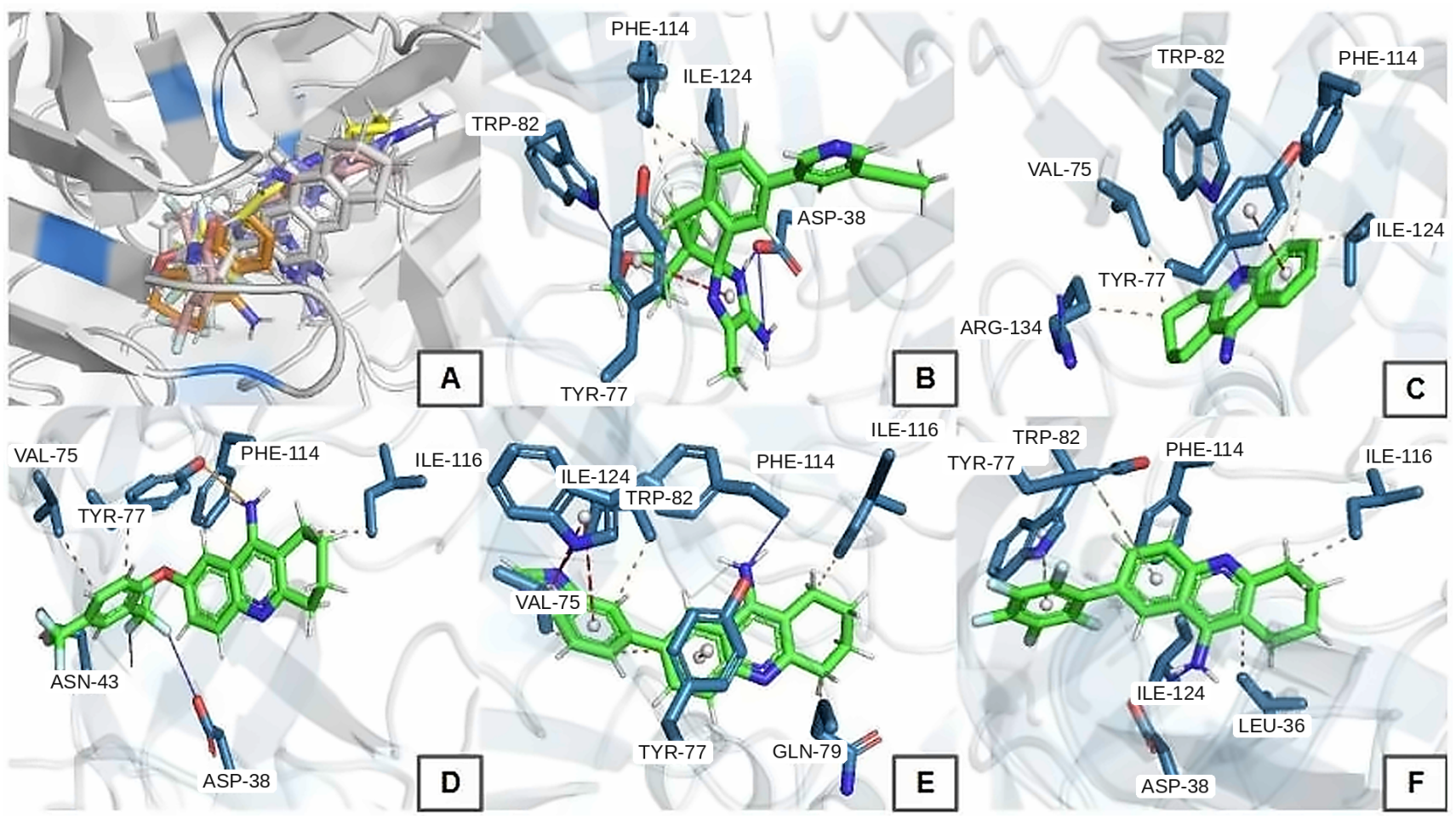
Interaction diagrams of Lanabecestat, Tacrine, Fragment_4, Fragment_33, and Fragment_65 within the BACE1 binding site. (A) Overlay of Tacrine (orange), Lanabecestat (purple), Fragment_4 (grey), Fragment_33 (yellow), and Fragment_65 (pink) with active site residues shown in blue. Panels (B), (C), (D), (E), and (F) depict individual interaction networks for Lanabecestat, Tacrine, Fragment_4, Fragment_33, and Fragment_65, respectively (blue/green lines represent hydrogen bonds, orange lines indicate hydrophobic contacts, and red lines represent *π*-cation/*π*-*π* interactions)

#### 3.3.3 Binding of selected Tacrine derivatives with GSK3*β* in comparison with Tacrine

GSK3*β* has a bilobal kinase fold, with an ATP-binding cleft anchored by hinge hydrogen bonds at Val135 and surrounded by a hydrophobic pocket (Phe67, Val70, Ala83, Leu188; Dajani et al. 2001; Bertrand et al. 2003). Laduviglusib (CHIR-99021) is a potent, selective ATP-competitive inhibitor (Ring et al. 2003). In docking numbering the hinge residues are Val139/Pro140 and the pocket residues Phe71, Val74, Ala87 and Leu192.

Fragment_4 and Fragment_64 each matched three of the four core hydrophobic residues, matching Tacrine and exceeding Laduviglusib, Fragment_32 and Fragment_6 retained 2 out of 4 reference contacts; Fragment_33 and Fragment_65 matched one (Figure 5). Certain derivatives added polar contacts not seen for Tacrine: hydrogen bonds to Asn190 (Fragment_4, Fragment_6, Fragment_65) and Arg145 (Fragment_33), *π*-stacking with Phe71 and a halogen bond to Asp137 (Fragment_64). None of the eight compounds, including Laduviglusib, formed the hinge hydrogen bond at Val139/Pro140 in the docked poses.

**Figure 5:**
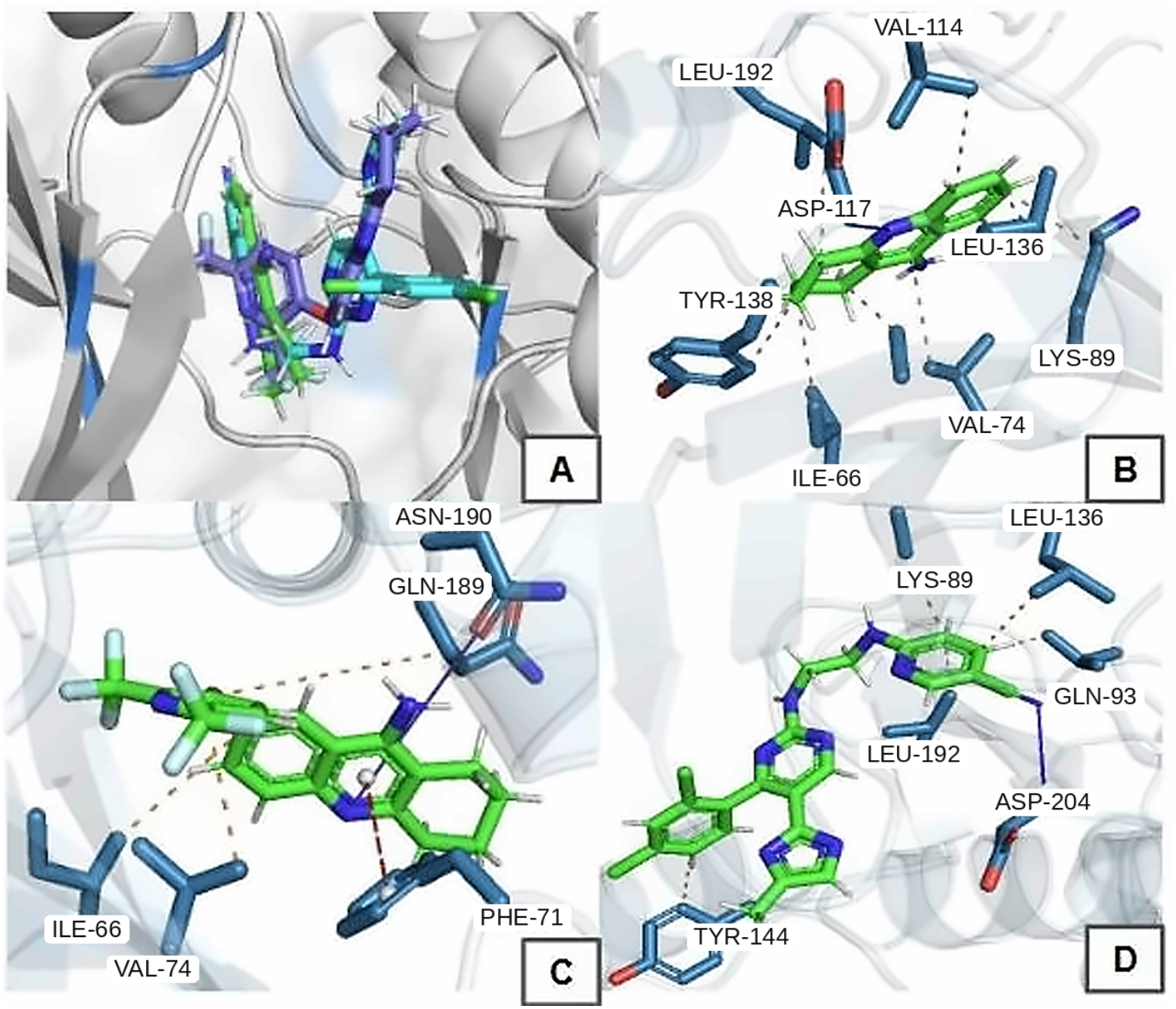
Interaction diagrams of Tacrine, Laduviglusib, and Fragment_4 within the GSK3*β* binding site. (A) Overlay of Tacrine (green), Laduviglusib (cyan), and Fragment_4 (purple) with active site residues shown in blue. Panels (B), (C), and (D) depict individual interaction networks for Tacrine, Laduviglusib, and Fragment_4, respectively (blue/green lines represent hydrogen bonds, orange lines indicate hydrophobic contacts, and red lines represent *π*-cation/*π*-*π* interactions).

### 3.4 C7 decoration preserves the electronic profile of the Tacrine scaffold

To further evaluate our selected derivatives, DFT calculations were executed for the 6 selected derivatives, the DFT study results using B3LYP/6-311G(d,p), water as solvent, point out that the C7 decoration preserves the electronic character of Tacrine and further tunes the properties in a favorable direction (Figure 6; Table 1 and detailed control molecule data available in Supplementary Table 3). The HOMO–LUMO gaps of the derivatives (4.13–4.36 eV) are within the bracket that of Tacrine (4.33 eV), and five of the six derivatives are narrower by 0.11–0.20 eV, indicating slightly higher polarizability. Among the derivatives the stability is also retained with their hardness (2.06–2.18 eV) matches Tacrine (2.17 eV), and softness is equal or slightly higher in five of six derivatives (0.237–0.242 versus 0.231 eV^−1^). Fragment_4 is the only derivative with a marginally wider gap (4.36 eV) and lower softness (0.229 eV^−1^), a difference of 0.03 eV from Tacrine, shows a clearest gain is in electron-accepting capacity. Five of the six derivatives have a higher electron affinity than Tacrine (1.44–2.06 eV versus 1.34 eV) and a higher electrophilicity index (2.99–4.13 eV versus 2.83 eV), and four (Fragments_4, 6, 64 and 65) have a LUMO (*−*1.78 to *−*2.06 eV) that lies well below that of Tacrine (*−*1.34 eV). The decorated rings therefore make the scaffold a stronger *π*-acceptor, which may complement the aromatic stacking at Trp86 and Trp286 in AChE and the Phe contacts at BACE1 and GSK3*β*. (A detailed data on the electronic profile of control molecules of each target is available in Supplementary Figure 2). Fragment_33 is the closest electronic match to Tacrine: its HOMO (*−*5.62 eV), LUMO (*−*1.44 eV), gap (4.18 eV), hardness (2.09 eV) and electronegativity (3.53 eV) differ from Tacrine’s (*−*5.67, *−*1.34, 4.33, 2.17 and 3.50 eV) by 0.15 eV or less. Together, these data show that the C7 substituents add polarizability and acceptor strength without compromising the electronic stability of the parent molecule core scaffold.

**Figure 6:**
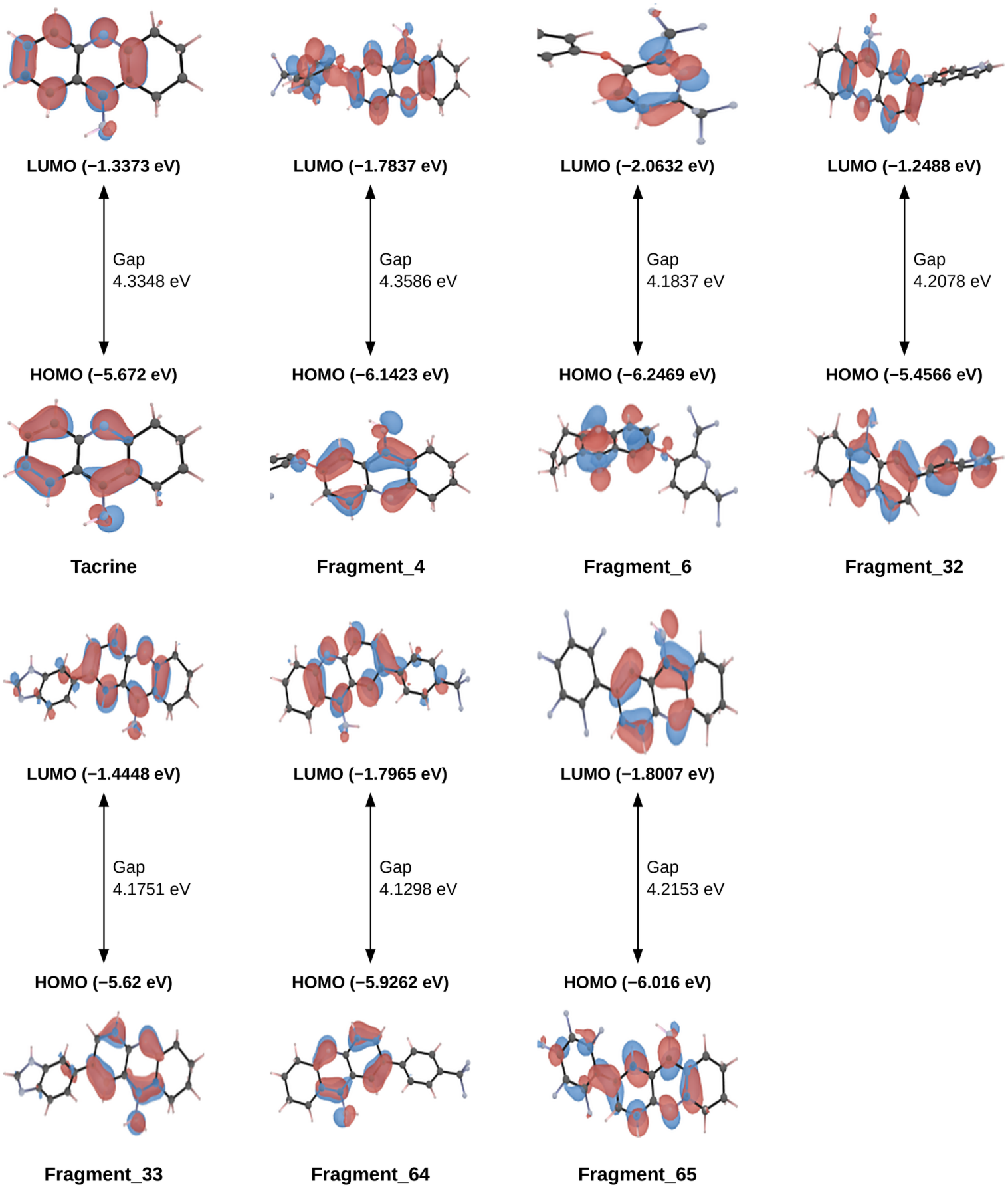
Frontier molecular orbitals of Tacrine, the reference drugs of 3 selected targets (Donepezil, Lanabecestat, Laduviglusib) and the six C7-decorated fragments (Fragment_4, 6, 32, 33, 64 and 65), calculated at the B3LYP/6-311G(d,p) level with water as solvent. For each molecule the LUMO (top) and HOMO (bottom) are shown with their orbital energies (eV) and the HOMO–LUMO gap.

**Table 1:**
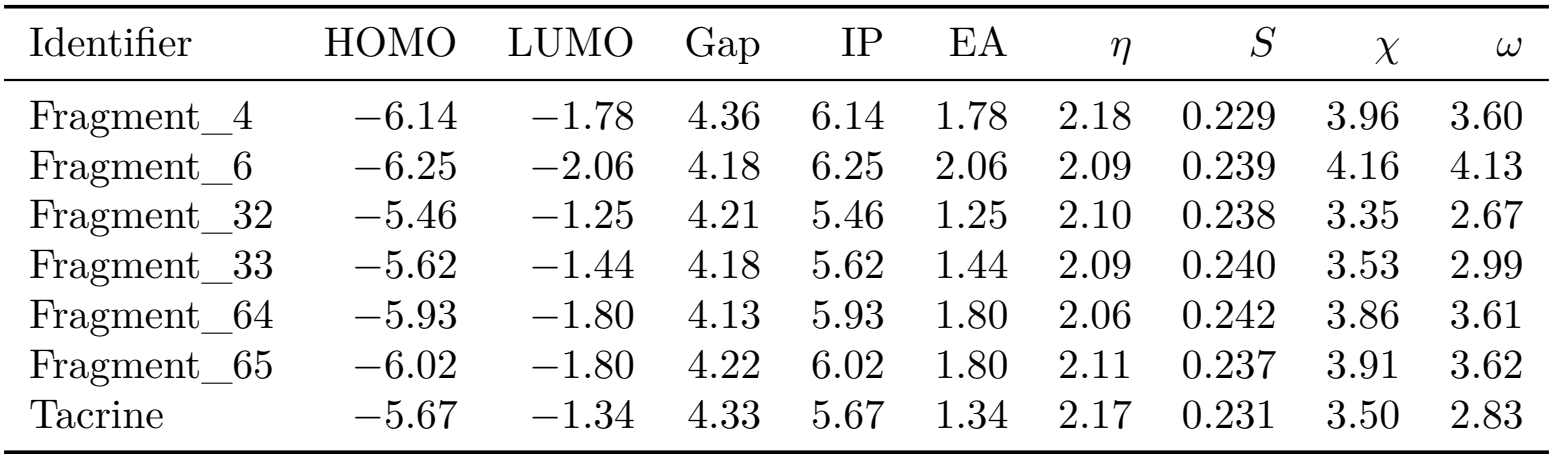
DFT-derived frontier orbital energies and global reactivity descriptors (B3LYP/6-311G(d,p), water) of the six C7-decorated fragments and Tacrine. HOMO, LUMO, gap (HOMO–LUMO), ionization potential (IP = *−E*_HOMO_), electron affinity (EA = *−E*_LUMO_), hardness (*η* = (IP *−* EA)*/*2), electronegativity (*χ* = (IP + EA)*/*2) and electrophilicity index (*ω* = *χ*^2^*/*2*η*) are in eV; softness (*S* = 1*/*2*η*) is in eV*^−^*^1^.

Having confirmed that the electronic profile of the scaffold is retained, the six derivatives were next profiled for drug-likeness, synthetic accessibility and CNS-relevant properties.

### 3.5 The leads keep a CNS-compatible physicochemical profile

Despite their larger size (313–427 Da versus 198 Da for Tacrine), the C7-decorated derivatives showcased favorable drug-likeness and synthetic accessibility. All six derivatives have SA scores of 2.237–2.783, close to Tacrine (2.010) and within the readily synthesizable range. The QED values of the derivatives (0.372–0.645) stay within a drug-like range, with Fragment_64 closest to the parent (QED 0.645, SA 2.237, identical TPSA of 38.9 Å^2^). Fragments_32 and 33 also exceed a QED of 0.5 (0.528 and 0.552) while satisfying all four Lipinski criteria.

The AChE, BACE1 and GSK3*β* are all known central nervous system targets, for the same reason an ideal candidate must cross the BBB. All six leads were predicted to be BBB-permeant (BBB_Martins 0.773–0.963, threshold 0.5; Martins et al. 2012), and their TPSA values (38.9–67.6 Å^2^) were well below that of Laduviglusib (115.2 Å^2^), which is predicted BBB-negative (0.252) (Table 2). Since Tacrine is a small CNS-active drug (198 Da), it exhibits the best SA and BBB values (BBB 0.993) and a higher QED than every selected derivatives, as expected for the smallest molecule in the set; here we are trying to look into how much of this profile the larger, decorated derivatives keep.

**Table 2:**
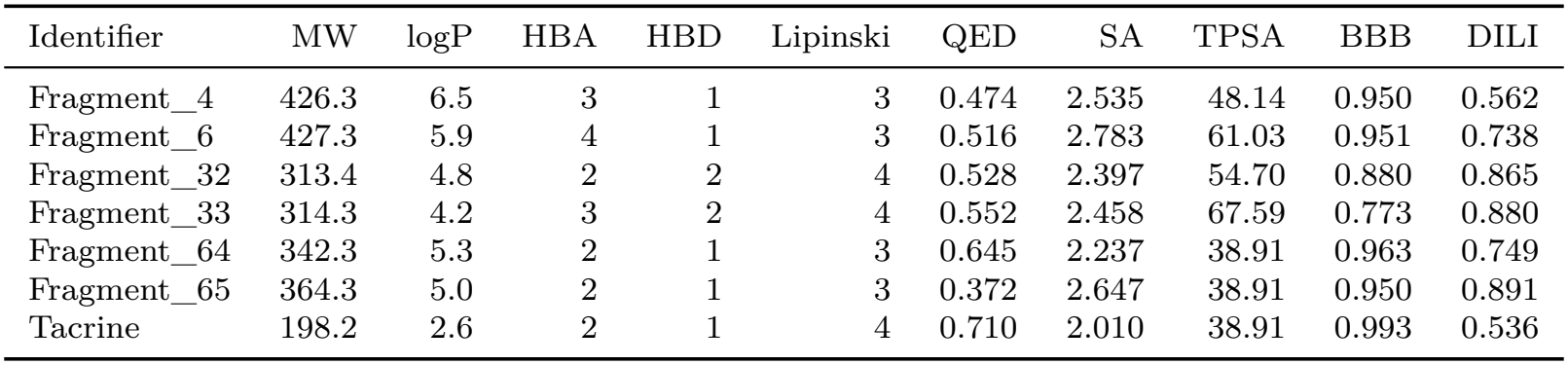
Physico-chemical, drug-likeness, and predicted BBB permeability profile of the six C7-decorated fragments and reference compounds. BBB_Martins reports the predicted probability of blood–brain barrier permeability (0–1 scale); a value >0.5 is classed as permeable and a value <0.5 as non-permeable. DILI is the predicted probability of drug-induced liver injury (0–1 scale); higher values indicate higher predicted risk. (Physico-chemical profile of target specific control molecules are provided in Supplementary Table 4)

Fragment_64 kept the most: a BBB probability of 0.963, close to Tacrine, together with the highest QED (0.645), the lowest SA score (2.237) and a TPSA of 38.9 Å^2^ among the six selected derivatives. Fragments_4, 6 and 65 also had high BBB probabilities (0.950–0.951). Fragments_32 and 33 satisfied all four Lipinski criteria; Fragment_32 combined a QED of 0.528 with a BBB probability of 0.880, and Fragment_33 had a QED of 0.552 and the lowest BBB probability of the six (0.773), still well above the 0.5 threshold. The decorated derivatives therefore add the C7 substituents needed for multitarget binding while remaining predicted CNS-permeant.

Predicted DILI probabilities of all six leads (0.562–0.891) were higher than that of Tacrine (0.536), with Fragment_4 the closest. This is consistent with the design, which targeted only the C7 site of CYP-mediated bioactivation to a reactive quinone intermediate. Idiosyncratic DILI is multifactorial and can arise from dose, competing clearance routes, mitochondrial toxicity and bile salt export pump (BSEP) inhibition (Stepan et al. 2011), so removing a liability at one known site does not guarantee a lower overall risk. Modification at a known bioactivation site still remains a standard first step in risk mitigation (Kalgutkar 2020), and further optimization at other positions will be needed to address the broader hepatotoxicity liability.

### 3.6 Lead molecule selection from selected Tacrine derivatives

Fragments_4, 64 and 33 were selected for further thorough analysis because together they cover the strengths of the series. Fragment_4 ranked top by docking across the three targets, including the best BACE1 score of all 68 derivatives, and matched three of the four core hydrophobic GSK3*β* residues. Fragment_64 gave the most balanced profile, with the best AChE docking score (*−*13.237 kcal/mol), the highest QED (0.645), the lowest SA score (2.237) and the highest predicted BBB probability (0.963) of the six leads, plus consistent interaction coverage at all three targets. Fragment_33 was the only derivative to reproduce all six Donepezil contacts in AChE, gave the closest electronic match to Tacrine and satisfied all four Lipinski criteria (QED 0.552).

Fragment_65 was not carried forward due to its lowest QED (0.372), the weakest AChE interaction coverage and the highest predicted DILI probability of the six (0.891). MD simulations and MM-PBSA calculations were completed for all six leads, Tacrine and the reference drugs (Supplementary Table 5); the trajectory and interaction analyses below focus on Fragments_33, 4 and 64.

### 3.7 Molecular dynamics confirms more favorable and more persistent binding than Tacrine

The three selected leads were examined in the MD simulations, first for ligand stability and persistence of the docked interactions, and then for MM-PBSA binding free energies.

Parent Tacrine dissociated from AChE in all three replicate MD runs, shifted its pose in BACE1 and remained bound only in GSK3*β* (ligand RMSD, Figure 7; protein RMSD and RMSF, Supplementary Figures 3 and 4). Tacrine interaction profiles were therefore evaluated from the full trajectory for GSK3*β*, the dominant conformational cluster for BACE1 and the pre-dissociation window for AChE. In AChE, Fragments_33, 4 and 64 showed greater target retention than Tacrine.

**Figure 7:**
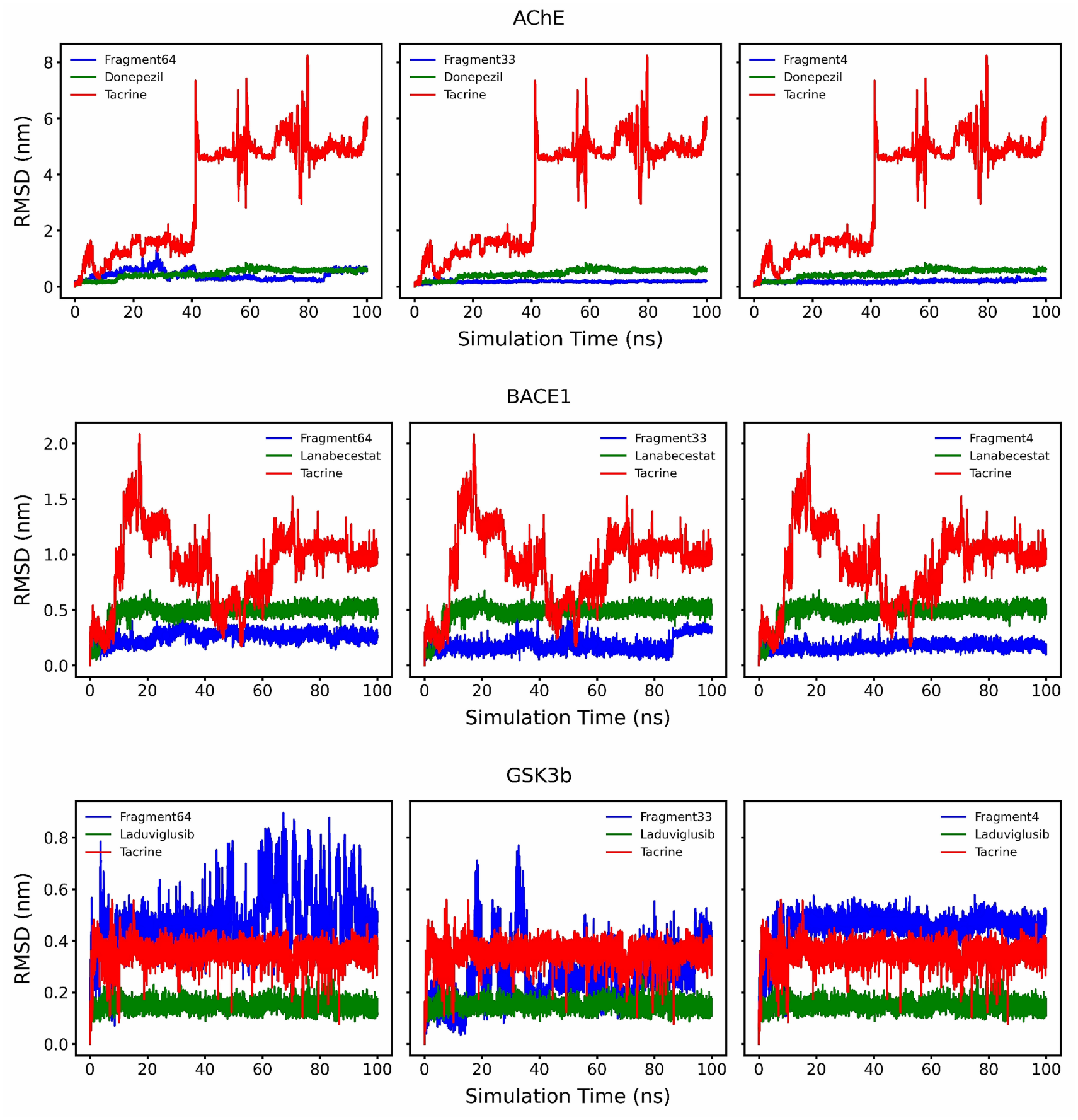
Ligand RMSD profiles for selected derivatives and reference controls across all target proteins evaluated in this study.

To test whether the docked interactions persist, PLIP interaction fingerprints were recomputed across multiple MD frames. The reference drugs behaved as expected, which supports the simulation set-up: Donepezil kept its Phe294 hydrogen bond and core CAS/PAS contacts (Trp85, Trp285, Tyr336 and Tyr340), and Lanabecestat maintained its Asp38 contact. Fragment_33 showed the highest docking–MD concordance. It retained the Phe294 (AChE) and Phe114 (BACE1) hydrogen bonds together with its core hydrophobic contacts, and its docked Arg145 hydrogen bond at GSK3*β* became a stable water-mediated bridge. Fragments_4 and 64 preserved their key hydrophobic interactions at all three targets, with stable hydrogen-bond and *π*-stacking retention.

MM-PBSA calculations gave more favorable binding free energies for all three leads than for Tacrine at every selected target (Table 3): *−*21.984 to *−*22.745 kcal/mol versus *−*14.676 kcal/mol at AChE, *−*18.244 to *−*21.085 versus *−*14.038 kcal/mol at BACE1 and *−*18.117 to *−*22.537 versus *−*13.344 kcal/mol at GSK3*β*. Fragment_4 had the lowest energy of the three leads at all three targets. These values are consistent with C7 decoration strengthening predicted binding relative to Tacrine; the larger size of the decorated molecules may also contribute to the lower energies.

**Table 3:**
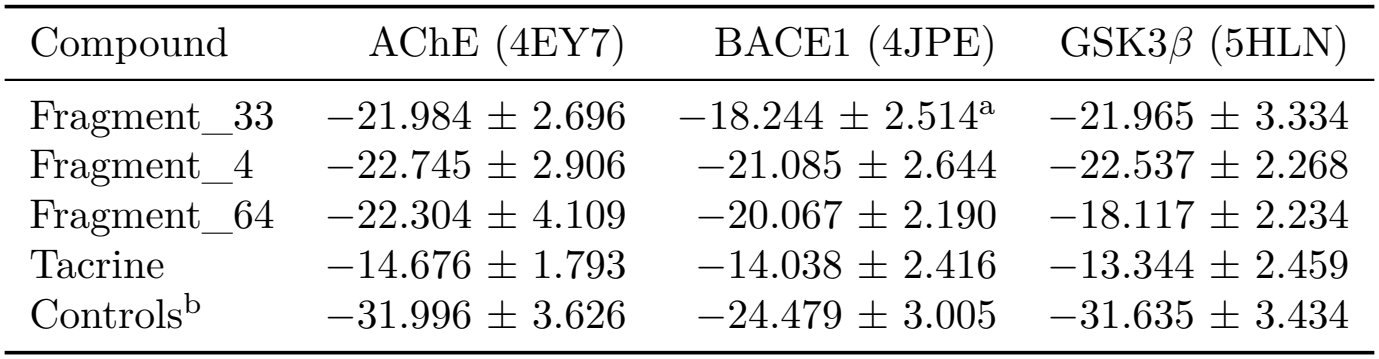
MM-PBSA binding free energies (kcal/mol) for the three MD-progressed fragments and reference compounds (a Flagged for extended sampling (simulation time was extended to another 50 ns for the convergence of the system).b The control row reports the binding energy for the individual targets (Donepezil for AChE, Lanabecestat for BACE1, and Laduviglusib for GSK3*β*, respectively).

| Compound | AChE (4EY7) | BACE1 (4JPE) | GSK3*β* (5HLN) |
|---|---|---|---|
| Fragment_33 | −21.984 ± 2.696 | −18.244 ± 2.514<sup>a</sup> | −21.965 ± 3.334 |
| Fragment_4 | −22.745 ± 2.906 | −21.085 ± 2.644 | −22.537 ± 2.268 |
| Fragment_64 | −22.304 ± 4.109 | −20.067 ± 2.190 | −18.117 ± 2.234 |
| Tacrine | −14.676 ± 1.793 | −14.038 ± 2.416 | −13.344 ± 2.459 |
| Controls<sup>b</sup> | −31.996 ± 3.626 | −24.479 ± 3.005 | −31.635 ± 3.434 |

Taken together, the C7-decorated derivatives outperform Tacrine in predicted binding and interaction coverage at AChE, BACE1 and GSK3*β* while keeping a Tacrine-like electronic profile and a CNS-compatible property profile.

Based on the observations mentioned, we propose three modifications for the next design cycle: lowering lipophilicity of Fragments_4 and 64, for example by replacing heavily halogenated or aryl groups with polar or sp^3^-rich substituents; adding a hinge-directed hydrogen-bond donor or acceptor to engage Val139/Pro140 in GSK3*β*; and rebalancing polarity in Fragment_33 to improve BBB permeability. Experimental work should then test enzyme inhibition at all three targets, whether C7 decoration blocks reactive-metabolite formation in liver microsome and trapping assays, BBB permeability and hepatocyte toxicity. Replicated, longer MD simulations and alchemical free-energy calculations would refine the ranking of the leads.

## 4 Limitations and future directions

This study is entirely computational. None of the fragments has been synthesized or assayed, and the results are predictions that require experimental validation before any statement about inhibitory activity or safety can be made. Docking scores from AutoDock Vina are empirical estimates and were used only to shortlist candidates; they are not binding free energies. The MM-PBSA energies were computed without an entropy term from the final 10 ns of each trajectory, so they are effective enthalpies that are better suited to comparing related ligands than to estimating absolute affinities, and the differences among the three selected fragments are of the same order as the reported standard deviations. The ADMET, BBB and DILI values are machine-learning predictions that carry the coverage and biases of their training data. All six fragments had higher predicted DILI probabilities than Tacrine, so the C7 modification should not be read as reducing overall hepatotoxicity risk until experimentally proven. The effect of C7 decoration on metabolic bioactivation was not evaluated computationally, and the larger size of the decorated molecules relative to Tacrine may contribute to their more favorable docking and MM-PBSA values; a size-matched C7 substituent was not included. Docking-derived halogen bonds were not retained during MD, which reflects in part the limits of a non-polarizable force field (Franchini et al. 2018), and at BACE1 no fragment surpassed Lanabecestat. Fragments_33, 4 and 64 should next be synthesized and tested against AChE, BACE1 and GSK3*β*, together with hepatocyte toxicity assays.

## 5 Conclusion

The socio-economic effects as well as the death rates associated with Alzheimer’s disease (AD) impose a global burden due to its chronic and progressive nature as a neurodegenerative disorder. Unlike diseases that have a single target, the multifaceted characteristics of Alzheimer’s render single-target treatments less effective. Also it is crucial to develop drug design strategies that aim to target multiple disease pathways at the same time. Research indicates that the Tacrine molecule has the capacity to interact with various targets of AD concurrently, but its associated toxicity majorly limits its applicability. Herein we have modified the C7 position of the Tacrine scaffold, and this has shown improvement over the parent molecule at AChE and GSK3*β* in docking and preserved baseline binding at BACE1. At AChE, all decorated candidates outperformed Tacrine, and Fragment_33 uniquely reproduced all six core CAS/PAS contacts of Donepezil, whereas the parent molecule Tacrine failed to replicate the same. At BACE1, Fragment_65 and Fragment_4 contacted the catalytic Asp38 through a hydrogen bond and a halogen bond, respectively, and Fragment_33 formed dual contacts at Phe114 and Trp82. At GSK3*β*, Fragment_4 and Fragment_64 matched the major core hydrophobic contacts made by Tacrine. The MD simulation studies further supported the finding that Fragment_33, Fragment_4, and Fragment_64 bound all three targets more favorably than Tacrine by MM-PBSA. Fragment_33 showed the highest retention of docking-derived interactions, retaining its Phe294 (AChE) and Phe114 (BACE1) hydrogen bonds, while Fragment_4 and Fragment_64 preserved key hydrophobic, hydrogen-bonding, and *π*-stacking contacts. Binding free energies remained below those of the optimized single-target controls, as expected for a multi-target series. Together, these results identify Fragment_33, Fragment_4, and Fragment_64 as potential Tacrine-based multi-target-directed ligands. They support C7-decorated Tacrines as a starting point for the synthesis and experimental validation of multi-target activity against AChE, BACE1, and GSK3*β*.

## Abbreviations

ACh: acetylcholine
AChE: acetylcholinesterase
AD: Alzheimer’s disease
ADMET: absorption, distribution, metabolism, excretion and toxicity
BACE1: *β*-secretase 1
BBB: blood–brain barrier
CAS: catalytic active site
DFT: density functional theory
DILI: drug-induced liver injury
GSK3*β*: glycogen synthase kinase-3*β*
HOMO/LUMO: highest occupied/lowest unoccupied molecular orbital
MD: molecular dynamics
MM-PBSA: molecular mechanics Poisson–Boltzmann surface area
MTDL: multi-target-directed ligand
PAS: peripheral anionic site
PLIP: protein–ligand interaction profiler
QED: quantitative estimate of drug-likeness
RMSD: root-mean-square deviation
RMSF: root-mean-square fluctuation
SA: synthetic accessibility
TPSA: topological polar surface area.

## Author Contributions

AM: Conceptualization, Methodology, Investigation, Formal analysis, Writing original draft. DKR: Software, Resources, Writing contribution to original draft (selected sections) and review. NM: Software, Resources and review. JKK: Software, Resources and review. PMK: Software, Resources, and review. PS: Software, Resources, Supervision, review and editing. LP: Supervision and Review. All authors contributed to the article and approved the submitted version.

## Supplementary Material

The supplementary document contains all the supplementary tables and figures mentioned in the article.

## Data Availability Statement

The datasets generated and analyzed in this study, including docking scores, molecular dynamics trajectories and MM-PBSA outputs, are not publicly available because they were generated within QpiAI’s proprietary computational pipeline. The data are available from the corresponding author upon reasonable request. The Supplementary Material contains the docking energies, PLIP interaction profiles, DFT descriptors and MM-PBSA energies for the molecules discussed in the text.

## References

Abraham, M. J., T. Murtola, R. Schulz, et al. 2015. “GROMACS: High Performance Molecular Simulations Through Multi-Level Parallelism from Laptops to Supercomputers.” SoftwareX 1: 19–25.

Ahmad, V., I. Alotibi, A. A. Alghamdi, A. Ahmad, Q. M. S. Jamal, and S. Srivastava. 2024. “Computational Approaches to Evaluate the Acetylcholinesterase Binding Interaction with Taxifolin for the Management of Alzheimer’s Disease.” Molecules 29 (3): 674.

Asiri, Y. A., and G. A. Mostafa. 2010. “Donepezil.” In Profiles of Drug Substances, Excipients and Related Methodology, vol. 35. Academic Press.

Becke, A. D. 1993. “Density-Functional Thermochemistry. III. The Role of Exact Exchange.” J. Chem. Phys. 98 (7): 5648–52. 10.1063/1.464913.

Bernetti, M., and G. Bussi. 2020. “Pressure Control Using Stochastic Cell Rescaling.” The Journal of Chemical Physics 153 (11).

Bertrand, J. A., S. Thieffine, A. Vulpetti, et al. 2003. “Structural Characterization of the GSK-3*β* Active Site Using Selective and Non-Selective ATP-Mimetic Inhibitors.” Journal of Molecular Biology 333 (2): 393–407.

Bharadwaj, S., A. Dubey, U. Yadava, S. K. Mishra, S. G. Kang, and V. D. Dwivedi. 2021. “Exploration of Natural Compounds with Anti-SARS-CoV-2 Activity via Inhibition of SARS-CoV-2 Mpro.” Briefings in Bioinformatics 22 (2): 1361–77.

Bubley, A., A. Erofeev, P. Gorelkin, E. Beloglazkina, A. Majouga, and O. Krasnovskaya. 2023. “Tacrine-Based Hybrids: Past, Present, and Future.” International Journal of Molecular Sciences 24 (2): 1717.

Bussi, G., D. Donadio, and M. Parrinello. 2007. “Canonical Sampling Through Velocity Rescaling.” The Journal of Chemical Physics 126 (1): 014101.

Cavalli, A., M. L. Bolognesi, A. Minarini, et al. 2008. “Multi-Target-Directed Ligands to Combat Neurodegenerative Diseases.” Journal of Medicinal Chemistry 51 (3): 347–72.

Cheung, J., M. J. Rudolph, F. Burshteyn, et al. 2012. “Structures of Human Acetylcholinesterase in Complex with Pharmacologically Important Ligands.” Journal of Medicinal Chemistry 55 (22): 10282–86.

Coimbra, J. R., R. Resende, J. B. Custódio, J. A. Salvador, and A. E. Santos. 2024. “BACE1 Inhibitors for Alzheimer’s Disease: Current Challenges and Future Perspectives.” Journal of Alzheimer’s Disease 101 (s1): S53–78.

Čolović, M. B., D. Z. Krstić, T. D. Lazarević-Pašti, A. M. Bondžić, and V. M. Vasić. 2013. “Acetylcholinesterase Inhibitors: Pharmacology and Toxicology.” Current Neuropharmacology 11 (3): 315–35. 10.2174/1570159X11311030006.

Crismon, M. L. 1994. “Tacrine: First Drug Approved for Alzheimer’s Disease.” Annals of Pharmacotherapy 28 (6): 744–51. 10.1177/106002809402800612.

Dajani, R., E. Fraser, S. M. Roe, et al. 2001. “Crystal Structure of Glycogen Synthase Kinase 3*β*: Structural Basis for Phosphate-Primed Substrate Specificity and Autoinhibition.” Cell 105 (6): 721–32.

Darden, T., D. York, and L. Pedersen. 1993. “Particle Mesh Ewald: An n·log(n) Method for Ewald Sums in Large Systems.” The Journal of Chemical Physics 98 (12): 10089–92.

Di Pietro, O., J. Juarez-Jimenez, D. Muñoz-Torrero, C. A. Laughton, and F. J. Luque. 2017. “Unveiling a Novel Transient Druggable Pocket in BACE-1 Through Molecular Simulations: Conformational Analysis and Binding Mode of Multisite Inhibitors.” PLoS ONE 12 (5): e0177683.

Dolinsky, T. J., P. Czodrowski, H. Li, et al. 2007. “PDB2PQR: Expanding and Upgrading Automated Preparation of Biomolecular Structures for Molecular Simulations.” Nucleic Acids Research 35 (suppl_-2): W522–25.

Duthey, B. 2013. “Background Paper 6.11: Alzheimer Disease and Other Dementias.” A Public Health Approach to Innovation 6: 1–74.

Eberhardt, J., D. Santos-Martins, A. F. Tillack, and S. Forli. 2021. “AutoDock Vina 1.2.0: New Docking Methods, Expanded Force Field, and Python Bindings.” Journal of Chemical Information and Modeling 61 (8): 3891.

Essmann, U., L. Perera, M. L. Berkowitz, T. Darden, H. Lee, and L. G. Pedersen. 1995. “A Smooth Particle Mesh Ewald Method.” The Journal of Chemical Physics 103 (19): 8577–93.

Fereidoonnezhad, M., A. Mostoufi, M. Eskandari, S. Zali, and F. Aliyan. 2018. “Multitarget Drug Design, Molecular Docking and PLIF Studies of Novel Tacrine-Coumarin Hybrids for the Treatment of Alzheimer’s Disease.” Iranian Journal of Pharmaceutical Research 17 (4).

Fereidoonnezhad, M., S. Zali, M. Eskandari, D. Afshar, and F. Aliyan. 2018. “Molecular Docking and PLIF Studies of Novel Tacrine-Naphtoquinone Hybrids Based on Multi-Target-Directed Ligand Approach for Alzheimer’s Disease.” Jundishapur Journal of Natural Pharmaceutical Products.

Fialková, V., J. Zhao, K. Papadopoulos, et al. 2022. “LibINVENT: Reaction-Based Generative Scaffold Decoration for in Silico Library Design.” Journal of Chemical Information and Modeling 62 (9): 2046–63.

Franchini, D., F. Dapiaggi, S. Pieraccini, A. Forni, and M. Sironi. 2018. “Halogen Bonding in the Framework of Classical Force Fields: The Case of Chlorine.” Chemical Physics Letters 712: 89–94.

Fronza, M. G., D. Alves, D. Pratiò, and L. Savegnago. 2023. “The Neurobiology and Therapeutic Potential of Multi-Targeting *β*-Secretase, Glycogen Synthase Kinase 3*β* and Acetylcholinesterase in Alzheimer’s Disease.” Ageing Research Reviews 90: 102033.

Geerlings, P., F. De Proft, and W. Langenaeker. 2003. “Conceptual Density Functional Theory.” Chemical Reviews 103 (5): 1793–874.

Grabowska, W., M. Bijak, R. Szelenberger, et al. 2025. “Acetylcholinesterase as a Multifunctional Target in Amyloid-Driven Neurodegeneration: From Dual-Site Inhibitors to Anti-Aggregation Strategies.” International Journal of Molecular Sciences 26 (17): 8726.

He, J., and K. Y. Tam. 2024. “Dual-Target Inhibitors of Cholinesterase and GSK-3*β* to Modulate Alzheimer’s Disease.” Drug Discovery Today 29 (4): 103914.

Hess, B., H. Bekker, H. J. Berendsen, and J. G. Fraaije. 1997. “LINCS: A Linear Constraint Solver for Molecular Simulations.” Journal of Computational Chemistry 18 (12): 1463–72.

Hockney, R. W. 1970. “The Potential Calculation and Some Applications.” Methods in Computational Physics 20: 135.

Hornak, V., R. Abel, A. Okur, B. Strockbine, A. Roitberg, and C. Simmerling. 2006. “Comparison of Multiple Amber Force Fields and Development of Improved Protein Backbone Parameters.” Proteins 65 (3): 712–25. 10.1002/prot.21123.

Hunt, K. W., A. W. Cook, R. J. Watts, et al. 2013. “Spirocyclic *β*-Site Amyloid Precursor Protein Cleaving Enzyme 1 (BACE1) Inhibitors: From Hit to Lowering of Cerebrospinal Fluid (CSF) Amyloid *β* in a Higher Species.” Journal of Medicinal Chemistry 56 (8): 3379–403.

Jiang, X., H. Lu, J. Li, et al. 2020. “A Natural BACE1 and GSK3*β* Dual Inhibitor Notopterol Effectively Ameliorates the Cognitive Deficits in APP/PS1 Alzheimer’s Mice by Attenuating Amyloid-*β* and Tau Pathology.” Clinical and Translational Medicine 10 (3): e50.

Kalgutkar, A. S. 2020. “Designing Around Structural Alerts in Drug Discovery.” Journal of Medicinal Chemistry 63 (12): 6276–302. 10.1021/acs.jmedchem.9b00917.

Kollman, P. A., I. Massova, C. Reyes, et al. 2000. “Calculating Structures and Free Energies of Complex Molecules: Combining Molecular Mechanics and Continuum Models.” Accounts of Chemical Research 33 (12): 889–97.

Kryger, G., I. Silman, and J. L. Sussman. 1999. “Structure of Acetylcholinesterase Complexed with E2020 (Aricept): Implications for the Design of New Anti-Alzheimer Drugs.” Structure 7 (3): 297–307.

Kumari, R., R. Kumar, Open Source Drug Discovery Consortium, and A. Lynn. 2014. “G_mmpbsa: A GROMACS Tool for High-Throughput MM-PBSA Calculations.” Journal of Chemical Information and Modeling 54 (7): 1951–62.

Landrum, G., P. Tosco, B. Kelly, et al. 2015. RDKit.

Lauretti, E., O. Dincer, and D. Pratiò. 2020. “Glycogen Synthase Kinase-3 Signaling in Alzheimer’s Disease.” Biochimica Et Biophysica Acta (BBA)-Molecular Cell Research 1867 (5): 118664.

Lee, C., W. Yang, and R. G. Parr. 1988. “Development of the Colle-Salvetti Correlation-Energy Formula into a Functional of the Electron Density.” Phys. Rev. B 37 (2): 785–89. 10.1103/PhysRevB.37.785.

Lehtola, S., C. Steigemann, M. J. Oliveira, and M. A. Marques. 2018. “Recent Developments in Libxc—a Comprehensive Library of Functionals for Density Functional Theory.” SoftwareX 7: 1–5.

Liu, S., R. Fu, X. Cheng, S. P. Chen, and L. H. Zhou. 2012. “Exploring the Binding of BACE-1 Inhibitors Using Comparative Binding Energy Analysis (COMBINE).” BMC Structural Biology 12 (1): 21.

Llorens-Martín, M., J. Jurado, F. Hernández, and J. Ávila. 2014. “GSK-3*β*, a Pivotal Kinase in Alzheimer Disease.” Frontiers in Molecular Neuroscience 7: 46.

Ly, P. T., Y. Wu, H. Zou, et al. 2012. “Inhibition of GSK3*β*-Mediated BACE1 Expression Reduces Alzheimer-Associated Phenotypes.” The Journal of Clinical Investigation 123.

Mark, P., and L. Nilsson. 2001. “Structure and Dynamics of the TIP3P, SPC, and SPC/E Water Models at 298 k.” The Journal of Physical Chemistry A 105 (43): 9954–60.

Martins, I. F., A. L. Teixeira, L. Pinheiro, and A. O. Falcao. 2012. “A Bayesian Approach to in Silico Blood-Brain Barrier Penetration Modeling.” Journal of Chemical Information and Modeling 52 (6): 1686–97.

McEneny-King, A., W. Osman, A. N. Edginton, and P. P. Rao. 2017. “Cytochrome P450 Binding Studies of Novel Tacrine Derivatives: Predicting the Risk of Hepatotoxicity.” Bioorganic & Medicinal Chemistry Letters 27 (11): 2443–49.

Mishra, N., and A. Basu. 2013. “Exploring Different Virtual Screening Strategies for Acetylcholinesterase Inhibitors.” BioMed Research International 2013 (1): 236850.

Morais, R. B., M. D. Sacramento, C. Scimmi, et al. 2025. “DFT-Based Elucidation and Evaluation of Selenium-Modified Tacrine Derivatives: Theoretical and Physicochemical Insights for Alzheimer’s Disease Therapy.” Molecules 30 (12): 2553.

Nichols, E., C. E. Szoeke, S. E. Vollset, et al. 2019. “Global, Regional, and National Burden of Alzheimer’s Disease and Other Dementias, 1990–2016: A Systematic Analysis for the Global Burden of Disease Study 2016.” The Lancet Neurology 18 (1): 88–106. 10.1016/S1474-4422(18)30403-4.

O’Boyle, N. M., M. Banck, C. A. James, C. Morley, T. Vandermeersch, and G. R. Hutchison. 2011. “Open Babel: An Open Chemical Toolbox.” Journal of Cheminformatics 3 (1): 33.

Obi, J. O., A. C. Ikeme, P. E. Nwakama, and A. S. Undieh. 2023. “The Calabar Bean and Physostigmine: From African Ethno-Jurisprudence to Medicinal Discovery and Modern Pharmacotherapeutics.” In American Journal of Pharmacotherapy and Pharmaceutical Sciences, vol. 2.

Olsson, M. H., C. R. Søndergaard, M. Rostkowski, and J. H. Jensen. 2011. “PROPKA3: Consistent Treatment of Internal and Surface Residues in Empirical pKa Predictions.” Journal of Chemical Theory and Computation 7 (2): 525–37.

Palacio-Rodríguez, K., I. Lans, C. N. Cavasotto, and P. Cossio. 2019. “Exponential Consensus Ranking Improves the Outcome in Docking and Receptor Ensemble Docking.” Scientific Reports 9 (1): 5142.

Parr, R. G., L. v. Szentpály, and S. Liu. 1999. “Electrophilicity Index.” Journal of the American Chemical Society 121 (9): 1922–24. 10.1021/ja983494x.

Parr, R. G., and W. Yang. 1984. “Density Functional Approach to the Frontier-Electron Theory of Chemical Reactivity.” Journal of the American Chemical Society 106 (14): 4049–50.

Peitzika, S. C., and E. Pontiki. 2023. “A Review on Recent Approaches on Molecular Docking Studies of Novel Compounds Targeting Acetylcholinesterase in Alzheimer Disease.” Molecules 28 (3): 1084.

Querfurth, H. W., and F. M. LaFerla. 2010. “Alzheimer’s Disease.” New England Journal of Medicine 362 (4): 329–44. 10.1056/NEJMra0909142.

Ramsay, R. R., M. R. Popovic-Nikolic, K. Nikolic, E. Uliassi, and M. L. Bolognesi. 2018. “A Perspective on Multi-Target Drug Discovery and Design for Complex Diseases.” Clinical and Translational Medicine 7 (1): 3. 10.1186/s40169-017-0181-2.

Ring, D. B., K. W. Johnson, E. J. Henriksen, et al. 2003. “Selective Glycogen Synthase Kinase 3 Inhibitors Potentiate Insulin Activation of Glucose Transport and Utilization in Vitro and in Vivo.” Diabetes 52 (3): 588–95.

Rizzo, S., A. Bisi, M. Bartolini, et al. 2011. “Multi-Target Strategy to Address Alzheimer’s Disease: Design, Synthesis and Biological Evaluation of New Tacrine-Based Dimers.” European Journal of Medicinal Chemistry 46 (9): 4336–43.

Sagui, C., L. G. Pedersen, and T. A. Darden. 2004. “Towards an Accurate Representation of Electro-statics in Classical Force Fields: Efficient Implementation of Multipolar Interactions in Biomolecular Simulations.” The Journal of Chemical Physics 120 (1): 73–87.

Santos-Martins, D., Y. He, J. Eberhardt, et al. 2025. Meeko: Molecule Parametrization and Software Interoperability for Docking and Beyond.

Schake, P., S. N. Bolz, K. Linnemann, and M. Schroeder. 2025. “PLIP 2025: Introducing Protein–Protein Interactions to the Protein–Ligand Interaction Profiler.” Nucleic Acids Research 53 (W1): W463–65.

Sharma, S., K. Rahate, and R. Kumar. 2025. “Novel Emerging Targets Identification in Reducing Risk of Alzheimer’s Disease.” Central Nervous System Agents in Medicinal Chemistry 25 (4): 454–74.

Søndergaard, C. R., M. H. Olsson, M. Rostkowski, and J. H. Jensen. 2011. “Improved Treatment of Ligands and Coupling Effects in Empirical Calculation and Rationalization of pKa Values.” Journal of Chemical Theory and Computation 7 (7): 2284–95.

Sorour, A. A., R. G. Aly, H. M. Ragab, and A. Wahid. 2024. “Structure Modification Converts the Hepatotoxic Tacrine into Novel Hepatoprotective Analogs.” ACS Omega 9 (2): 2491.

Stepan, A. F., D. P. Walker, J. Bauman, et al. 2011. “Structural Alert/Reactive Metabolite Concept as Applied in Medicinal Chemistry to Mitigate the Risk of Idiosyncratic Drug Toxicity: A Perspective Based on the Critical Examination of Trends in the Top 200 Drugs Marketed in the United States.” Chemical Research in Toxicology 24 (9): 1345–410.

Stephens, P. J., F. J. Devlin, C. F. Chabalowski, and M. J. Frisch. 1994. “Ab Initio Calculation of Vibrational Absorption and Circular Dichroism Spectra Using Density Functional Force Fields.” J. Phys. Chem. 98 (45): 11623–27. 10.1021/j100096a001.

Sun, Q., M. R. Hermes, X. Wu, et al. 2026. The Python Simulations of Chemistry Framework: 10 Years of an Open-Source Quantum Chemistry Project.

Swanson, K., P. Walther, J. Leitz, et al. 2024. “ADMET-AI: A Machine Learning ADMET Platform for Evaluation of Large-Scale Chemical Libraries.” Bioinformatics 40 (7): btae416.

Toukmaji, A., C. Sagui, J. Board, and T. Darden. 2000. “Efficient Particle-Mesh Ewald Based Approach to Fixed and Induced Dipolar Interactions.” The Journal of Chemical Physics 113 (24): 10913–27.

Trott, O., and A. J. Olson. 2010. “AutoDock Vina: Improving the Speed and Accuracy of Docking with a New Scoring Function, Efficient Optimization, and Multithreading.” Journal of Computational Chemistry 31 (2): 455–61.

Wagner, F. F., J. A. Bishop, J. P. Gale, et al. 2016. “Inhibitors of Glycogen Synthase Kinase 3 with Exquisite Kinome-Wide Selectivity and Their Functional Effects.” ACS Chemical Biology 11 (7): 1952–63.

Wang, J., R. M. Wolf, J. W. Caldwell, P. A. Kollman, and D. A. Case. 2004. “Development and Testing of a General Amber Force Field.” Journal of Computational Chemistry 25 (9): 1157–74.

Wang, X., M. Ma, Y. Feng, J. Liu, and G. Wang. 2025. “Multifunctional Tacrine–Quinoline Hybrids as Cholinesterase Inhibitors, A*β* Aggregation Blockers, and Metal Chelators for Alzheimer’s Therapy.” Molecules 30 (17): 3489.

Wu, W. Y., Y. C. Dai, N. G. Li, et al. 2017. “Novel Multitarget-Directed Tacrine Derivatives as Potential Candidates for the Treatment of Alzheimer’s Disease.” Journal of Enzyme Inhibition and Medicinal Chemistry 32 (1): 572–87.

Wu, X., X. Ze, S. Qin, et al. 2024. “Design, Synthesis, and Biological Evaluation of Novel Tetrahydroacridin Hybrids with Sulfur-Inserted Linkers as Potential Multitarget Agents for Alzheimer’s Disease.” Molecules 29 (8): 1782.

Xu, Y., M. J. Li, H. Greenblatt, et al. 2012. “Flexibility of the Flap in the Active Site of BACE1 as Revealed by Crystal Structures and Molecular Dynamics Simulations.” Acta Crystallographica Section D: Biological Crystallography 68 (1): 13–25.

Yang, Y., A. Atiya, M. Alrouji, et al. 2025. “Identifying Donepezil-Like Compounds Against Acetylcholinesterase Using Molecular Docking, Dynamic Simulation, ADMET, and PCA: Therapeutic Management of Alzheimer’s Disease.” Journal of Chemistry 2025 (1): 2537269.

Yao, H., G. Uras, P. Zhang, et al. 2021. “Discovery of Novel Tacrine–Pyrimidone Hybrids as Potent Dual AChE/GSK-3 Inhibitors for the Treatment of Alzheimer’s Disease.” Journal of Medicinal Chemistry 64 (11): 7483–506.

Zhang, J., Y. Zhang, J. Wang, Y. Xia, J. Zhang, and L. Chen. 2024. “Recent Advances in Alzheimer’s Disease: Mechanisms, Clinical Trials and New Drug Development Strategies.” Signal Transduction and Targeted Therapy 9 (1): 211.

