## Supplementary Materials for "Machine learning-driven Tacrine molecule scaffold decoration for Alzheimer’s disease multitarget therapy"

***Supplementary Material***

### 1 **Supplementary Data**

This file accompanies the article “Machine learning-driven Tacrine molecule scaffold decoration for Alzheimer’s disease multitarget therapy” and contains Supplementary Figures and Tables.

### 2 **Supplementary Figures and Tables**

#### 2.1 **Supplementary Figures**

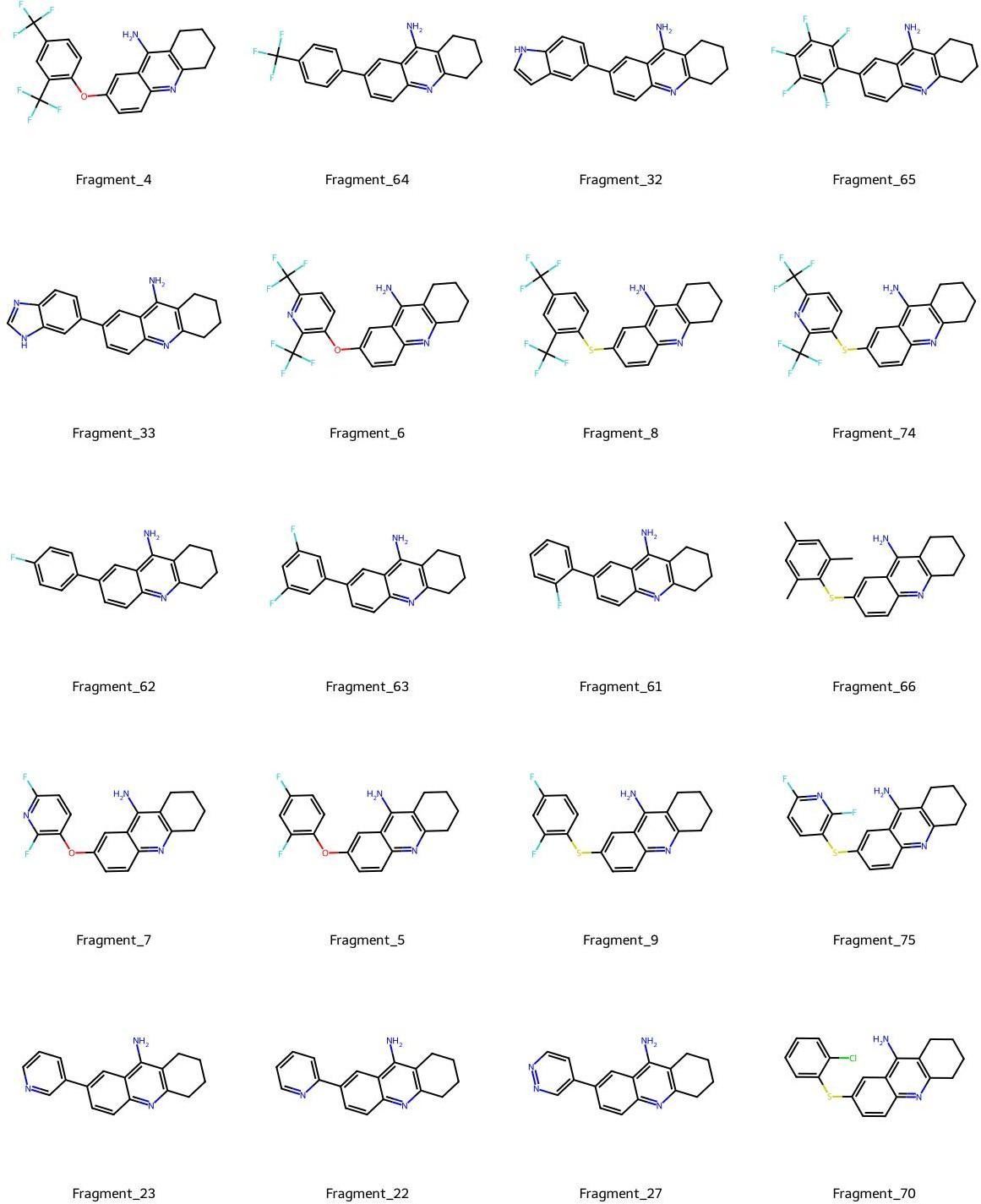

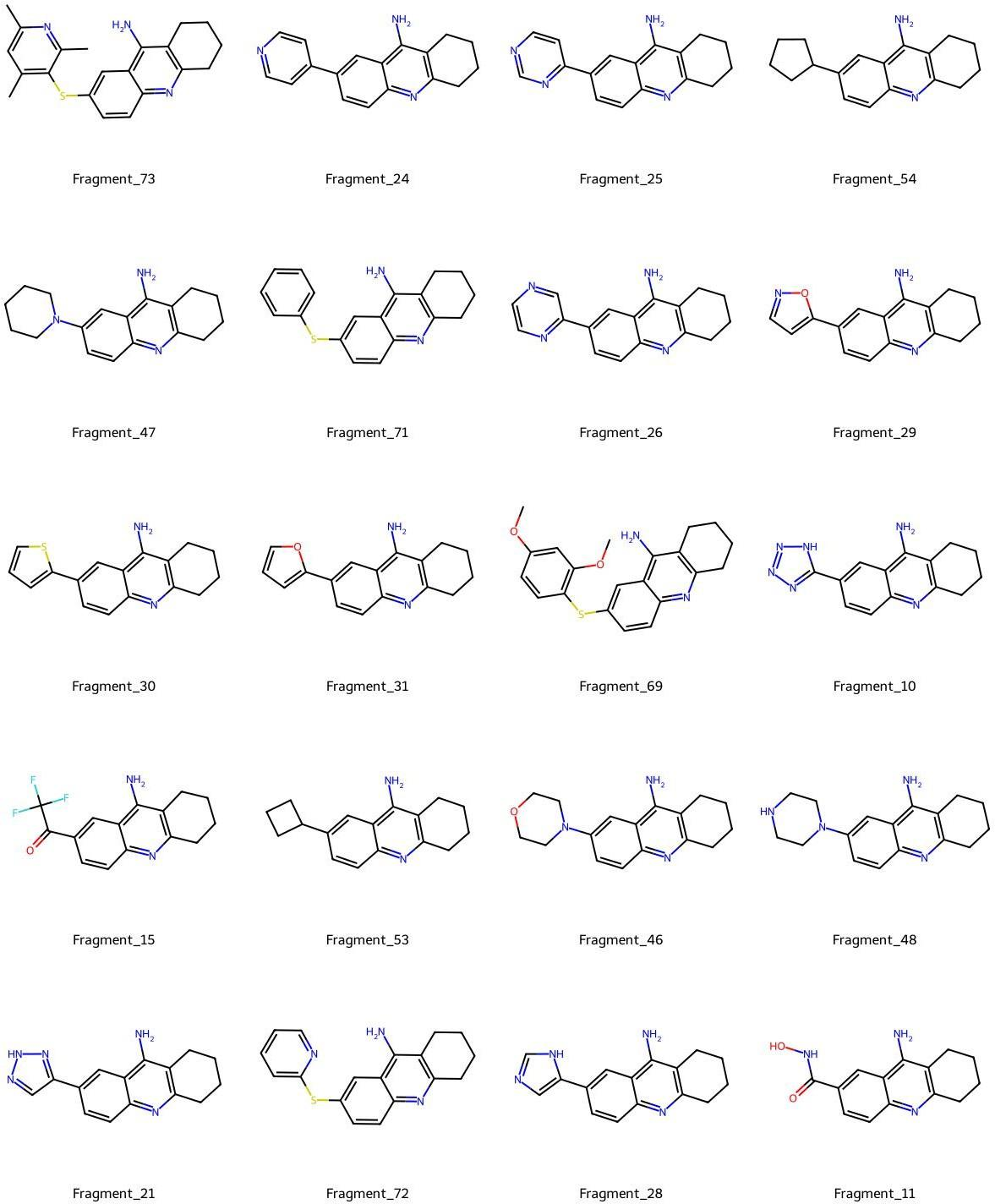

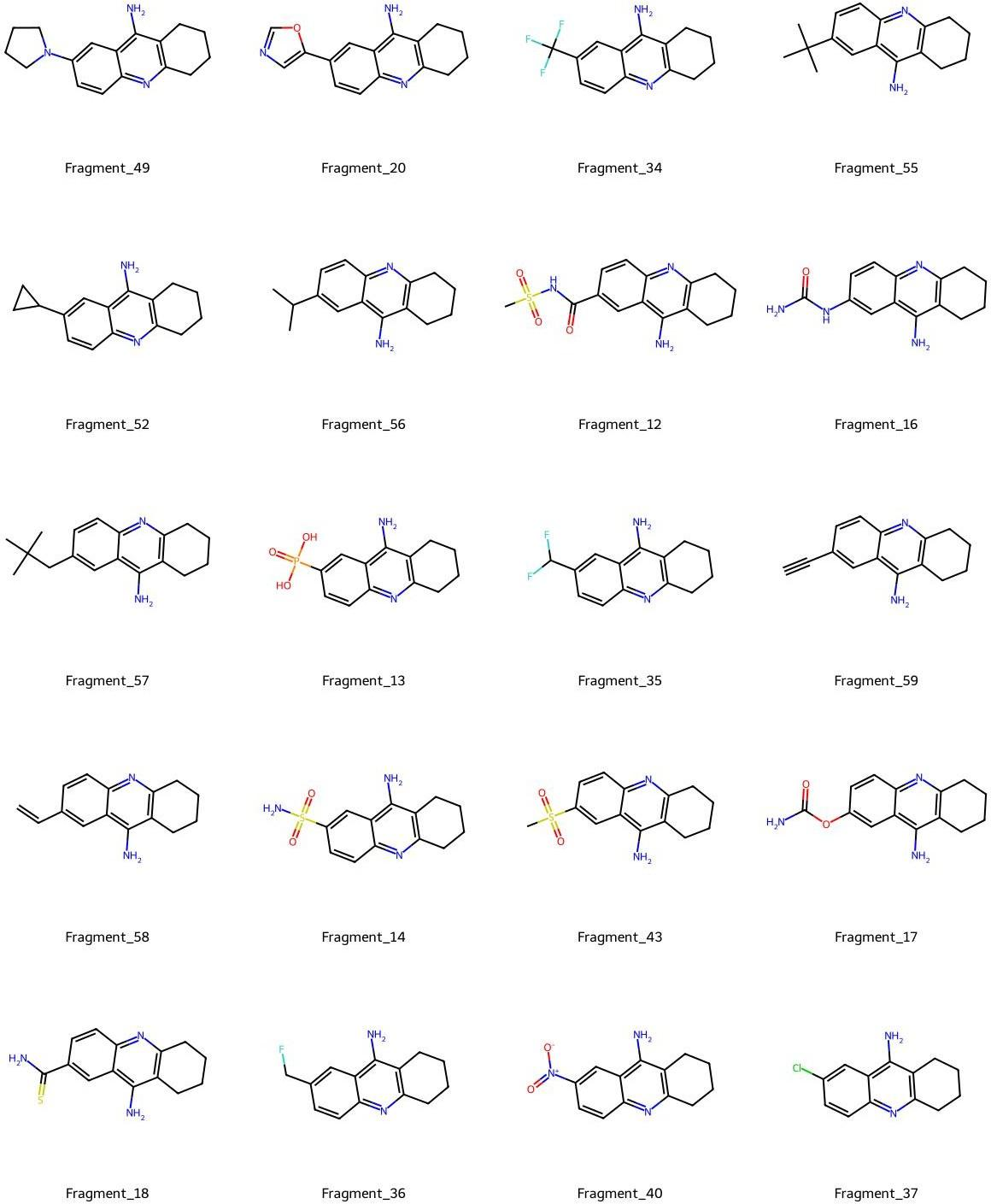

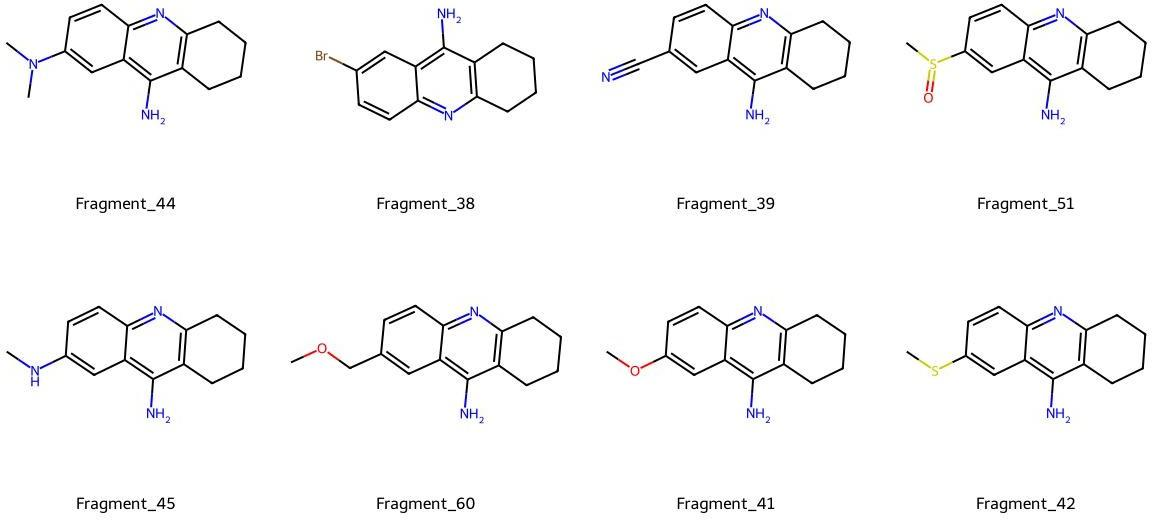

**Supplementary Figure 1.** Structures of all the scaffold-decorated molecules generated from the Tacrine scaffold (shown in four parts).

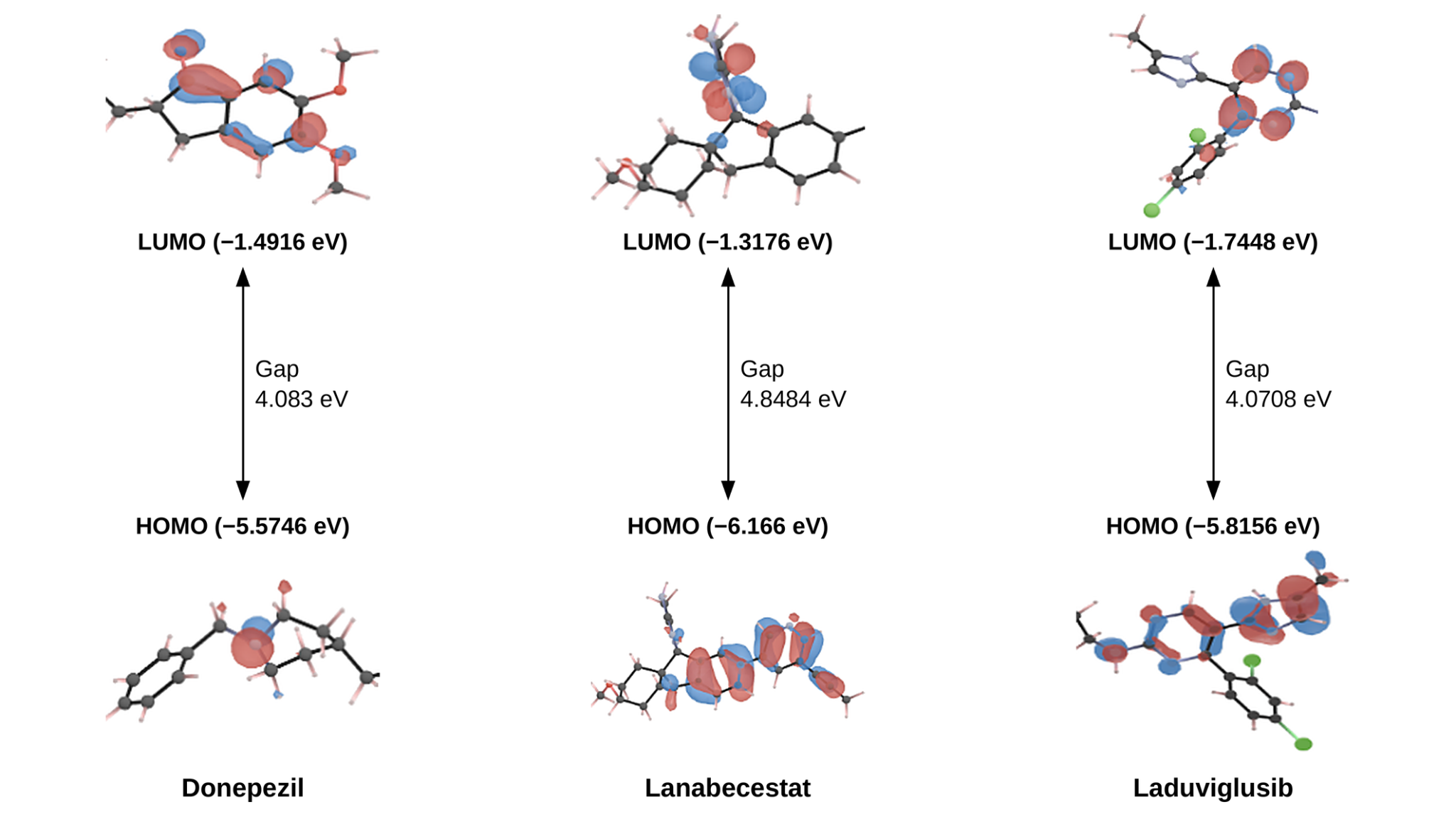

**Supplementary Figure 2.** Frontier molecular orbitals of Reference drugs of 3 selected targets (Donepezil, Lanabecestat, Laduviglusib) calculated at the B3LYP/6-311G(d,p) level with water as solvent. For each molecule the LUMO (top) and HOMO (bottom) are shown with their orbital energies (eV) and the HOMO–LUMO gap.

Relative to the reference drugs, the derivatives' gaps (4.13–4.36 eV) lie between those of Donepezil (4.08 eV) and Laduviglusib (4.07 eV) on one side and Lanabecestat (4.85 eV) on the other, with hardness (2.06–2.18 eV) and softness (0.229–0.242 eV⁻¹) inside the reference ranges (2.04–2.42 eV and 0.206–0.246 eV⁻¹). Their HOMO energies (−5.46 to −6.25 eV) span almost the same window as the controls (−5.57 to −6.17 eV), and four derivatives (Fragments 4, 6, 64 and 65) have a lower-lying LUMO (−1.78 to −2.06 eV) than any reference drug (−1.32 to −1.74 eV), making them stronger electron acceptors.

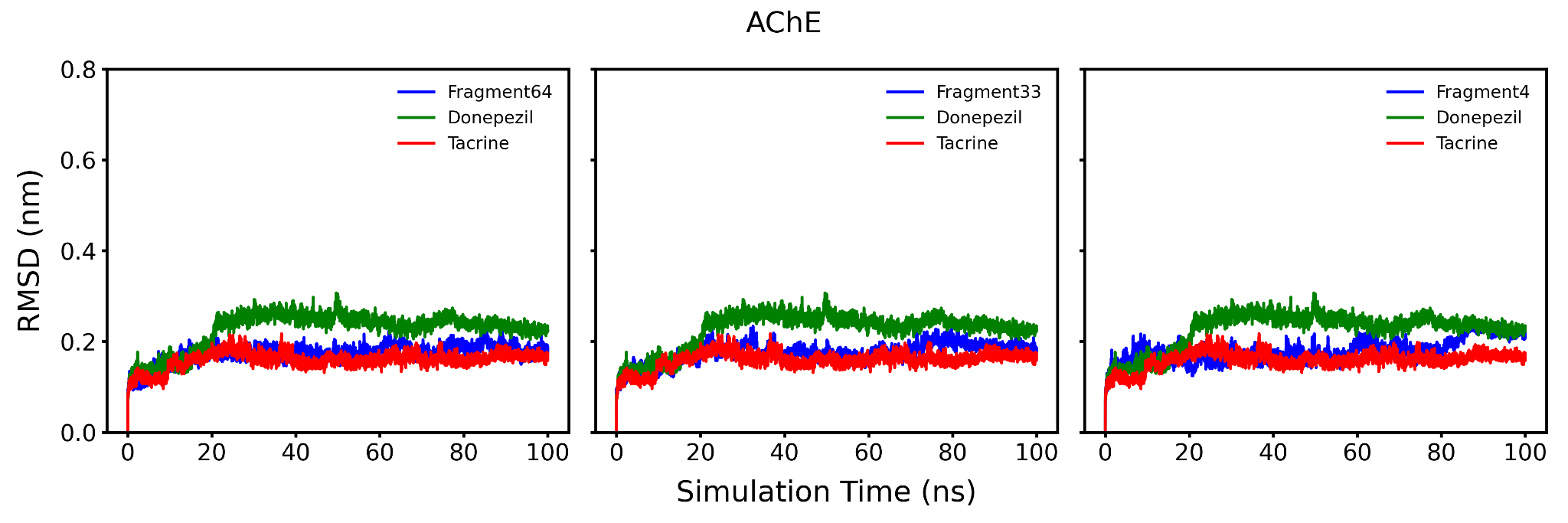

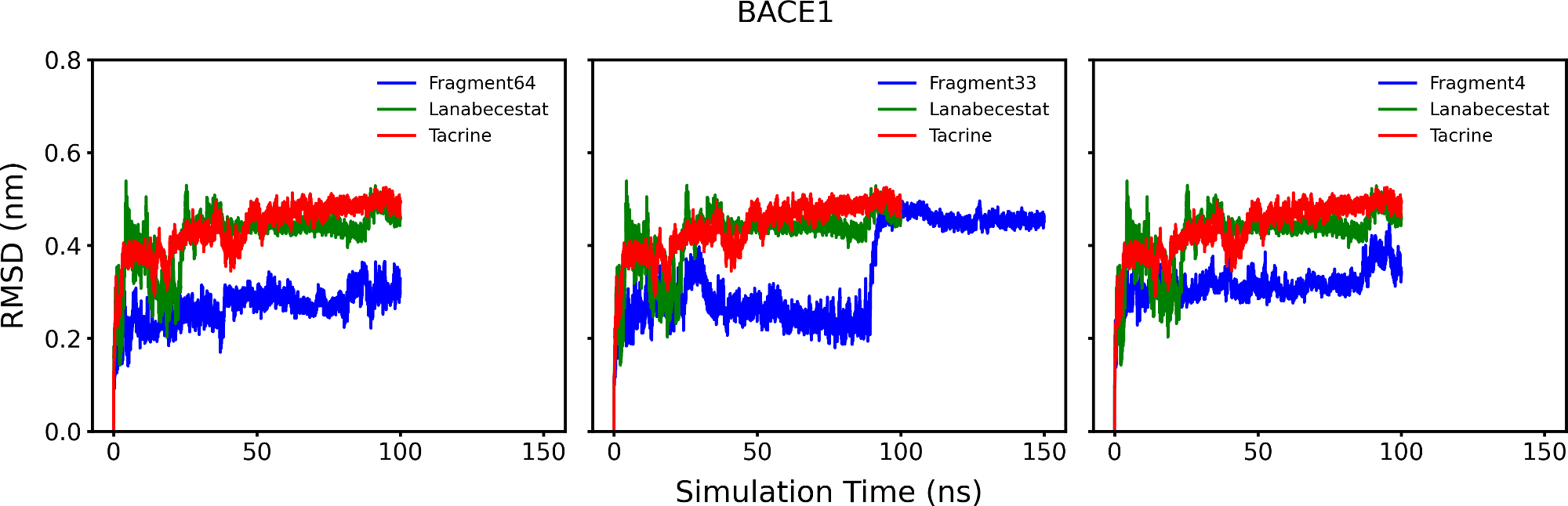

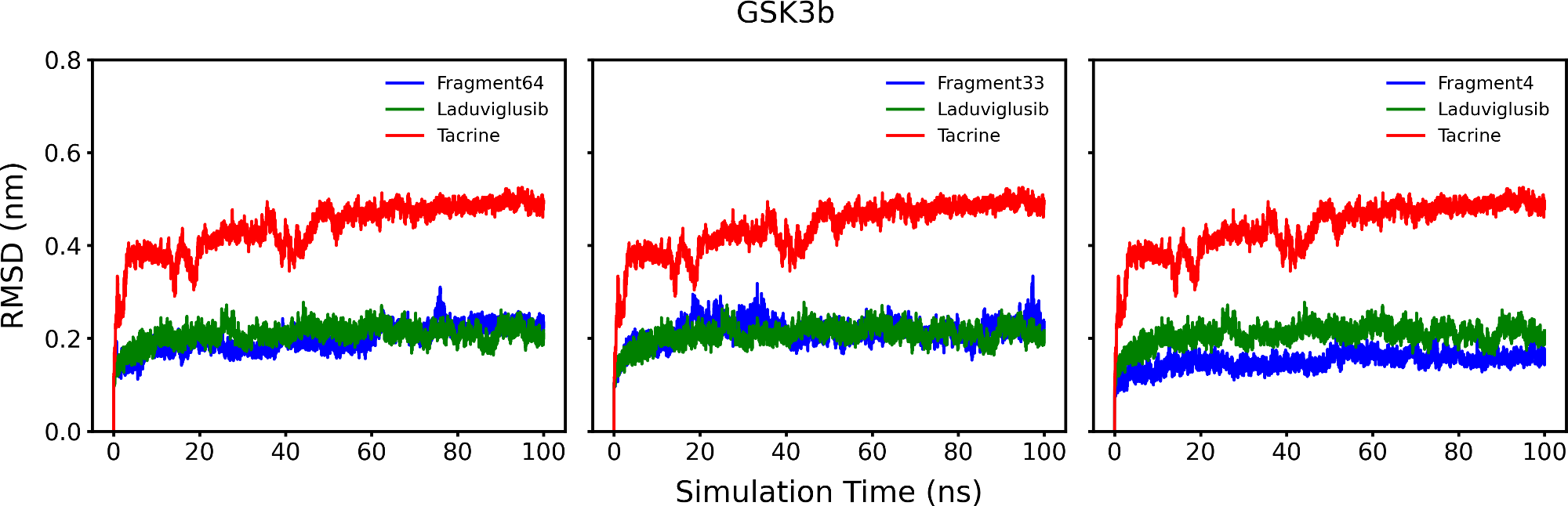

**Supplementary Figure 3.** Protein RMSD for all the target proteins along with Fragment decorated molecules, parent (Tacrine) and independent control of each target protein.

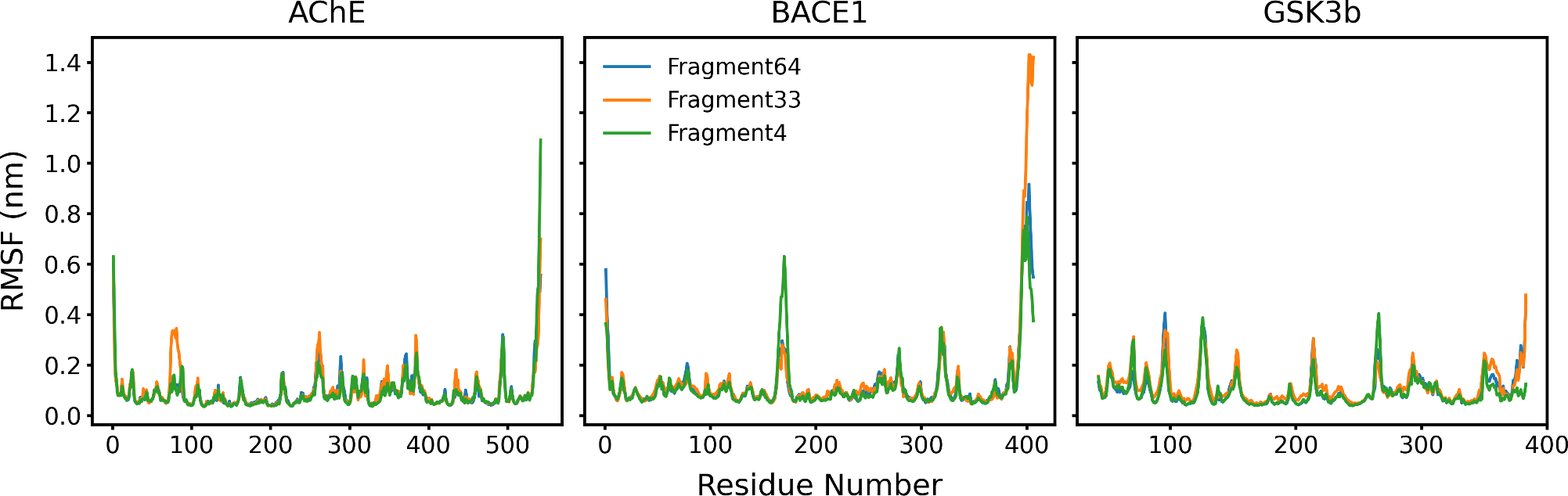

**Supplementary Figure 4.** Protein RMSF for all the target proteins along with the selected 3 Fragment decorated molecules.

#### 2.2 **Supplementary Tables**

**Supplementary Table 1.** Docking energy of all the scaffold decorated fragments across all the three targets (AChE, BACE1, GSK3β).

| **Identifier** | **AChE** | **BACE1** | **GSK3β** |
| --- | --- | --- | --- |
| Fragment_4 | -13.165 | -10.234 | -10.92 |
| Fragment_64 | -13.237 | -10.115 | -10.437 |
| Fragment_32 | -13.114 | -10.023 | -10.443 |
| Fragment_65 | -12.227 | -10.223 | -10.826 |
| Fragment_33 | -12.589 | -10.008 | -10.781 |
| Fragment_6 | -12.48 | -10.011 | -10.485 |
| Fragment_8 | -11.744 | -10.019 | -11.049 |
| Fragment_74 | -12.525 | -9.694 | -10.611 |
| Fragment_62 | -12.609 | -9.409 | -10.426 |
| Fragment_63 | -12.491 | -9.782 | -10.403 |
| Fragment_61 | -12.268 | -9.648 | -10.325 |
| Fragment_66 | -11.674 | -9.834 | -9.958 |
| Fragment_7 | -11.966 | -9.137 | -10.073 |
| Fragment_5 | -12.038 | -9.231 | -9.786 |
| Fragment_9 | -11.857 | -9.344 | -9.623 |
| Fragment_75 | -11.627 | -9.325 | -9.629 |
| Fragment_23 | -11.755 | -8.918 | -9.833 |
| Fragment_22 | -11.345 | -9.074 | -9.792 |
| Fragment_27 | -11.225 | -9.061 | -10.022 |
| Fragment_70 | -11.599 | -9.285 | -9.421 |
| Fragment_73 | -11.236 | -9.35 | -9.361 |
| Fragment_24 | -11.51 | -8.98 | -9.467 |
| Fragment_25 | -10.849 | -8.868 | -9.54 |
| Fragment_54 | -11.031 | -8.614 | -9.6 |
| Fragment_47 | -11.005 | -8.708 | -9.558 |
| Fragment_71 | -11.395 | -8.984 | -9.154 |
| Fragment_26 | -10.795 | -8.647 | -9.586 |
| Fragment_29 | -10.983 | -8.596 | -9.541 |
| Fragment_30 | -11.042 | -8.598 | -9.347 |
| Fragment_31 | -10.783 | -8.569 | -9.529 |
| Fragment_69 | -11.066 | -8.886 | -8.97 |
| Fragment_10 | -10.356 | -8.858 | -9.345 |
| Fragment_15 | -10.767 | -8.726 | -9.327 |
| Fragment_53 | -10.765 | -8.679 | -9.345 |
| Fragment_46 | -10.258 | -8.343 | -9.638 |
| Fragment_48 | -10.516 | -8.523 | -9.463 |
| Fragment_21 | -10.35 | -8.73 | -9.305 |
| Fragment_72 | -11.018 | -8.756 | -8.828 |
| Fragment_28 | -10.213 | -8.247 | -9.476 |
| Fragment_11 | -10.297 | -8.189 | -9.346 |
| Fragment_49 | -10.477 | -8.431 | -8.945 |
| Fragment_20 | -10.161 | -8.395 | -9.261 |
| Fragment_34 | -10.31 | -8.273 | -9.079 |
| Fragment_55 | -10.21 | -8.486 | -9.029 |
| Fragment_52 | -10.169 | -8.249 | -9.243 |
| Fragment_56 | -10.172 | -8.132 | -9.175 |
| Fragment_12 | -9.657 | -8.472 | -9.129 |
| Fragment_16 | -10.179 | -7.934 | -9.155 |
| Fragment_57 | -10.132 | -8.133 | -9.111 |
| Fragment_13 | -9.951 | -8.012 | -8.818 |
| Fragment_35 | -9.965 | -7.863 | -8.967 |
| Fragment_59 | -9.671 | -7.931 | -8.873 |
| Fragment_58 | -9.783 | -7.885 | -8.784 |
| Fragment_14 | -9.76 | -7.864 | -8.518 |
| Fragment_43 | -9.503 | -7.955 | -8.466 |
| Fragment_17 | -9.2 | -7.997 | -8.502 |
| Fragment_18 | -9.412 | -7.792 | -8.533 |
| Fragment_36 | -9.388 | -7.759 | -8.551 |
| Fragment_40 | -9.327 | -7.648 | -8.656 |
| Fragment_37 | -9.247 | -7.624 | -8.617 |
| Fragment_44 | -9.203 | -7.815 | -8.269 |
| Fragment_38 | -9.164 | -7.715 | -8.441 |
| Fragment_39 | -9.1 | -7.7 | -8.465 |
| Fragment_51 | -9.345 | -7.674 | -8.205 |
| Fragment_45 | -8.903 | -7.291 | -8.624 |
| Fragment_60 | -9.094 | -7.652 | -8.395 |
| Fragment_41 | -8.825 | -7.623 | -8.255 |
| Fragment_42 | -8.841 | -7.53 | -8.196 |
| **Parent (Tacrine)** | **-8.644** | **-7.443** | **-7.544** |
| **Controls** | **-11.959** | **-11.462** | **-9.396** |
|  | Donepezil | Lanabecestat | Laduviglusib |

**Supplementary Table 2.** PLIP interaction profile of 6 selected Fragments against all 3 targets.

| **Target** | **Complex name** | **Hydrophobic Interactions** | **Hydrogen Bonds** | **pi-Stacking** | **Halogen Bonds** | **Salt Bridge** |
| --- | --- | --- | --- | --- | --- | --- |
| AChE | 4EY7_Donepezil | TRP285; TYR336; PHE337; TYR340 | PHE294 | TRP85; TRP285 |  |  |
|  | 4EY7_Fragment_32 | TRP85; TYR336; PHE337; TYR340 | TYR123 | TRP285; TYR336; PHE337 |  |  |
|  | 4EY7_Fragment_33 | TRP85; TRP285; TYR336; PHE337; TYR340 | TYR123; PHE294 | TYR336; PHE337; TYR340 |  |  |
|  | 4EY7_Fragment_4 | TRP85; PHE296; TYR336; PHE337; TYR340 | TYR123 | TRP285; TYR336; TYR340 | SER292; ARG295 |  |
|  | 4EY7_Fragment_64 | TRP85; TRP285; VAL293; TYR336; PHE337; TYR340 | TYR123 | TYR336; PHE337; TYR340 | ARG295; TYR340 |  |
|  | 4EY7_Fragment_65 | TRP85; TYR336; TYR340 | TYR123 | TYR336; PHE337; TYR340 |  |  |
|  | 4EY7_Fragment_6 | TRP85; PHE296; TYR336; PHE337; TYR340 |  | TRP285; TYR336; TYR340 | ASP73; SER292; ARG295 |  |
|  | 4EY7_Laduviglusib | TRP285; PHE296; PHE337 | GLY120; TYR123; SER202 | TRP285 |  |  |
|  | 4EY7_Lanabecestat | THR82; TRP85; TRP285; PHE337; TYR340 | TYR71; ASP73; ASN86; TYR123; SER202; TYR340 | TRP285; TYR340 |  |  |
|  | 4EY7_Tacrine | TYR71; TRP285; PHE337; TYR340 | SER292 | TRP285; TYR340 |  |  |
| BACE1 | 4JPE_Donepezil | LEU36; VAL75; TYR77; TRP121; ILE124 | THR238 |  |  | ASP38 |
|  | 4JPE_Fragment_32 | TYR77; GLN79; PHE114; ILE124; ARG134 | TRP82 | TYR77 |  |  |
|  | 4JPE_Fragment_33 | VAL75; TYR77; GLN79; ILE116; ILE124 | TRP82; PHE114 | TYR77; TRP82 |  |  |
|  | 4JPE_Fragment_4 | VAL75; TYR77; PHE114; ILE116 | TYR77 |  | ASP38; ASN43 |  |
|  | 4JPE_Fragment_64 | VAL75; TYR77; GLN79; ILE116; ILE124 | PHE114 | TYR77; TRP82 |  |  |
|  | 4JPE_Fragment_65 | LEU36; PHE114; ILE116; ILE124 | ASP38 | TYR77; TRP82 |  |  |
|  | 4JPE_Fragment_6 | LEU36; VAL75; PHE114; ILE124; ARG134 | TRP82 | TYR77 |  |  |
|  | 4JPE_Laduviglusib | TYR77; PHE114; ILE124 | SER41; TYR77; TRP82; TYR204 | TRP82 |  |  |
|  | 4JPE_Lanabecestat | TYR77; PHE114; ILE124 | ASP38; TRP82 | TYR77 |  |  |
|  | 4JPE_Tacrine | VAL75; PHE114; ILE124; ARG134 | TRP82 | TYR77 |  |  |
| GSK3β | 5HLN_Donepezil | ILE66; VAL74; LYS89; VAL114; LEU136; TYR138; THR142; LEU192 | ARG145 |  |  |  |
|  | 5HLN_Fragment_32 | ILE66; VAL74; LYS89; LEU136; THR142; LEU192 |  |  |  |  |
|  | 5HLN_Fragment_33 | ILE66; VAL74; LYS89; LEU136; THR142 | ARG145 |  |  |  |
|  | 5HLN_Fragment_4 | ILE66; VAL74; ALA87; GLN189; LEU192 | ASN190 |  |  |  |
|  | 5HLN_Fragment_64 | ILE66; VAL74; ALA87; LYS89; VAL114; LEU136; TYR138; THR142; LEU192 |  |  |  |  |
|  | 5HLN_Fragment_65 | ILE66; VAL74; GLN189 | ASN190 |  |  |  |
|  | 5HLN_Fragment_6 | ILE66; VAL74; GLN189 | ASN190 | PHE71 |  |  |
|  | 5HLN_Laduviglusib | ALA87; VAL114; LEU136; THR142; TYR144; LEU192 | ASP204 |  |  |  |
|  | 5HLN_Lanabecestat | PHE71; ALA87; TYR138; GLN189; LEU192 | ILE66 |  |  |  |
|  | 5HLN_Tacrine | ILE66; VAL74; ALA87; LYS89; VAL114; LEU136; TYR138; LEU192 | ASP137 |  |  |  |

**Supplementary Table 3:** DFT-derived frontier orbital energies and global reactivity descriptors (B3LYP/6-311G(d,p), water) of the six C7-decorated fragments and reference compounds. HOMO, LUMO, gap (HOMO–LUMO), ionization potential (IP = −E_HOMO_), electron affinity (EA = −E_LUMO_), hardness (η = (IP − EA)/2), electronegativity (χ = (IP + EA)/2) and electrophilicity index (ω = χ²/2η) are in eV; softness (S = 1/2η) is in eV^−1^.

| **Identifier** | **HOMO** | **LUMO** | **Gap** | **IP** | **EA** | **η** | **S** | **χ** | **ω** |
| --- | --- | --- | --- | --- | --- | --- | --- | --- | --- |
| **Fragment_4** | −6.14 | −1.78 | 4.36 | 6.14 | 1.78 | 2.18 | 0.229 | 3.96 | 3.60 |
| **Fragment_6** | −6.25 | −2.06 | 4.18 | 6.25 | 2.06 | 2.09 | 0.239 | 4.16 | 4.13 |
| **Fragment_32** | −5.46 | −1.25 | 4.21 | 5.46 | 1.25 | 2.10 | 0.238 | 3.35 | 2.67 |
| **Fragment_33** | −5.62 | −1.44 | 4.18 | 5.62 | 1.44 | 2.09 | 0.240 | 3.53 | 2.99 |
| **Fragment_64** | −5.93 | −1.80 | 4.13 | 5.93 | 1.80 | 2.06 | 0.242 | 3.86 | 3.61 |
| **Fragment_65** | −6.02 | −1.80 | 4.22 | 6.02 | 1.80 | 2.11 | 0.237 | 3.91 | 3.62 |
| **Donepezil** | −5.57 | −1.49 | 4.08 | 5.57 | 1.49 | 2.04 | 0.245 | 3.53 | 3.06 |
| **Lanabecestat** | −6.17 | −1.32 | 4.85 | 6.17 | 1.32 | 2.42 | 0.206 | 3.74 | 2.89 |
| **Laduviglusib** | −5.82 | −1.74 | 4.07 | 5.82 | 1.74 | 2.04 | 0.246 | 3.78 | 3.51 |
| **Tacrine** | −5.67 | −1.34 | 4.33 | 5.67 | 1.34 | 2.17 | 0.231 | 3.50 | 2.83 |

**Supplementary Table 4.** Physico-chemical, drug-likeness, and predicted BBB permeability profile of the six C7-decorated fragments and reference compounds.BBB_Martins reports the predicted probability of blood–brain barrier permeability (0–1 scale); a value >0.5 is classed as permeable and a value <0.5 as non-permeable. DILI is the predicted probability of drug-induced liver injury (0–1 scale); higher values indicate higher predicted risk.

| **Identifier** | **MW** | **log*P*** | **HBA** | **HBD** | **Lipinski** | **QED** | **SA** | **TPSA** | **BBB** | **DILI** |
| --- | --- | --- | --- | --- | --- | --- | --- | --- | --- | --- |
| **Fragment_4** | 426.3 | 6.5 | 3 | 1 | 3 | 0.474 | 2.535 | 48.14 | 0.950 | 0.562 |
| **Fragment_6** | 427.3 | 5.9 | 4 | 1 | 3 | 0.516 | 2.783 | 61.03 | 0.951 | 0.738 |
| **Fragment_32** | 313.4 | 4.8 | 2 | 2 | 4 | 0.528 | 2.397 | 54.70 | 0.880 | 0.865 |
| **Fragment_33** | 314.3 | 4.2 | 3 | 2 | 4 | 0.552 | 2.458 | 67.59 | 0.773 | 0.880 |
| **Fragment_64** | 342.3 | 5.3 | 2 | 1 | 3 | 0.645 | 2.237 | 38.91 | 0.963 | 0.749 |
| **Fragment_65** | 364.3 | 5.0 | 2 | 1 | 3 | 0.372 | 2.647 | 38.91 | 0.950 | 0.891 |
| **Donepezil** | 379.5 | 4.3 | 4 | 0 | 4 | 0.747 | 2.677 | 38.77 | 0.991 | 0.169 |
| **Lanabecestat** | 412.5 | 4.2 | 5 | 1 | 4 | 0.750 | 4.534 | 72.86 | 0.875 | 0.444 |
| **Laduviglusib** | 465.3 | 4.9 | 7 | 3 | 4 | 0.331 | 2.849 | 115.20 | 0.252 | 0.932 |
| **Tacrine** | 198.2 | 2.6 | 2 | 1 | 4 | 0.710 | 2.010 | 38.91 | 0.9933 | 0.536 |

**Supplementary Table 5.** MM-PBSA BE of all the selected molecules from docking along with the controls and Parent Molecule (Tacrine).

| **Complex** | **van der Waals energy** | **Electrostatic energy** | **Polar solvation energy** | **SASA energy** | **Binding energy (kJ/mol)** |
| --- | --- | --- | --- | --- | --- |
| 4EY7_Donepezil | -199.234 +/- 11.789 | -14.778 +/- 5.775 | 101.590 +/- 12.703 | -21.451 +/- 0.747 | -133.872 +/- 15.173 |
| 4EY7_Tacrine | -76.608 +/- 7.020 | -14.269 +/- 4.192 | 37.773 +/- 7.036 | -8.299 +/- 0.584 | -61.403 +/- 7.502 |
| 4EY7_Fragment_4 | -197.936 +/- 12.799 | -26.417 +/- 6.170 | 150.074 +/- 13.425 | -20.889 +/- 0.884 | -95.167 +/- 12.159 |
| 4EY7_Fragment_6 | -196.013 +/- 10.771 | -31.731 +/- 7.274 | 157.949 +/- 12.805 | -20.826 +/- 0.816 | -90.621 +/- 13.141 |
| 4EY7_Fragment_32 | -153.497 +/- 9.280 | -9.331 +/- 4.354 | 85.900 +/- 9.135 | -16.755 +/- 0.734 | -93.683 +/- 11.784 |
| 4EY7_Fragment_33 | -177.018 +/- 9.212 | -48.454 +/- 10.838 | 151.830 +/- 11.999 | -18.337 +/- 0.736 | -91.979 +/- 11.280 |
| 4EY7_Fragment_64 | -159.798 +/- 11.000 | -9.836 +/- 8.374 | 94.254 +/- 27.862 | -17.944 +/- 0.992 | -93.322 +/- 17.193 |
| 4EY7_Fragment_65 | -169.472 +/- 9.571 | -22.425 +/- 4.360 | 117.272 +/- 9.167 | -18.069 +/- 0.852 | -92.694 +/- 10.596 |
| 4JPE_Lanabecestat | -194.806 +/- 10.671 | -65.233 +/- 7.878 | 180.718 +/- 13.570 | -23.101 +/- 0.895 | -102.422 +/- 12.575 |
| 4JPE_Tacrine | -84.083 +/- 5.564 | 0.359 +/- 5.960 | 34.462 +/- 8.994 | -9.471 +/- 0.638 | -58.733 +/- 10.107 |
| 4JPE_Fragment_4 | -181.579 +/- 12.132 | -14.707 +/- 5.370 | 127.208 +/- 11.048 | -19.140 +/- 0.775 | -88.218 +/- 11.063 |
| 4JPE_Fragment_6 | -172.576 +/- 10.147 | -13.210 +/- 8.386 | 110.528 +/- 10.913 | -19.097 +/- 0.867 | -94.355 +/- 12.608 |
| 4JPE_Fragment_32 | -167.059 +/- 9.718 | -31.369 +/- 6.910 | 152.439 +/- 17.620 | -18.136 +/- 0.872 | -64.125 +/- 17.936 |
| 4JPE_Fragment_33 | -160.925 +/- 8.793 | -42.677 +/- 8.271 | 144.092 +/- 13.656 | -16.823 +/- 0.755 | -76.333 +/- 10.521 |
| 4JPE_Fragment_64 | -151.061 +/- 7.986 | -26.609 +/- 5.546 | 110.653 +/- 8.368 | -16.943 +/- 0.709 | -83.960 +/- 9.164 |
| 4JPE_Fragmnet_65 | -163.384 +/- 9.959 | -28.622 +/- 6.781 | 125.376 +/- 11.378 | -19.244 +/- 0.793 | -85.874 +/- 10.760 |
| 5HLN_Laduviglusib | -230.144 +/- 11.763 | -40.718 +/- 6.367 | 159.789 +/- 11.235 | -21.287 +/- 0.868 | -132.360 +/- 14.372 |
| 5HLN_Tacrine | -108.653 +/- 13.521 | -5.146 +/- 5.163 | 70.345 +/- 18.613 | -12.377 +/- 1.020 | -55.830 +/- 10.287 |
| 5HLN_Fragment_4 | -149.303 +/- 11.064 | -7.223 +/- 13.513 | 79.592 +/- 20.733 | -17.362 +/- 1.371 | -94.296 +/- 9.489 |
| 5HLN_Fragment_6 | -169.568 +/- 9.834 | -2.863 +/- 6.757 | 126.708 +/- 9.409 | -20.047 +/- 0.860 | -65.770 +/- 11.707 |
| 5HLN_Fragment_32 | -149.171 +/- 10.154 | -5.098 +/- 13.258 | 96.695 +/- 17.018 | -15.905 +/- 0.842 | -73.478 +/- 11.248 |
| 5HLN_Fragment_33 | -167.879 +/- 10.232 | -40.825 +/- 7.196 | 133.820 +/- 14.544 | -17.016 +/- 0.758 | -91.901 +/- 13.951 |
| 5HLN_Fragment_64 | -137.677 +/- 8.364 | -13.191 +/- 4.113 | 90.329 +/- 11.096 | -15.263 +/- 0.785 | -75.802 +/- 9.346 |
| 5HLN_Fragment_65 | -151.416 +/- 9.250 | -34.673 +/- 7.498 | 99.193 +/- 8.143 | -15.908 +/- 0.737 | -102.804 +/- 11.820 |
